# Short-term dynamics of the gut bacterial community of the stingless bee *Tetragonisca angustula*: dominance shifts among resident taxa

**DOI:** 10.64898/2026.12.30.777552

**Authors:** Carlos E. Maldonado, Beatriz E. Padilla Hurtado, Paula Andrea Sepúlveda-Cano

## Abstract

Stingless bees (Apidae: Meliponini) harbor distinctive gut communities whose composition varies among host lineages, but few species have been described, and two questions remain open: how much these communities change over short intervals, and how much floral resources contribute to them. We profiled 16S rRNA V4 amplicons from pooled worker guts of ten *Tetragonisca angustula* colonies at two time points one month apart (August and September 2019) in Santa Marta, northern Colombia, and from nectaries of the three plant species dominating their pollen stores. Observed richness did not change (89.6 to 93.7 amplicon sequence variants (ASVs), p = 0.949), whereas evenness increased (Pielou J’ 0.334 to 0.443, p = 0.002). Community composition shifted (PERMANOVA R² = 0.201, p = 0.004), with no significant effect of colony identity. No core ASV was lost, and two more met the criterion at Time 2. The shift was driven by a single *Zymobacter* sp. population, which increased from 3.65% to 29.01% of gut reads in all ten colonies (p = 0.002), while *Snodgrassella* fell from 55.6% to 36.6% in eight of ten (p = 0.049). Turnover was confined to ASVs near the detection limit. Gut communities converged on the *Euphorbia milii* nectary profile (Bray-Curtis 0.546 to 0.315, p = 0.004), measured against nectaries sampled once at the first time point, but three resident ASVs account for three quarters of that change, removing them abolishes it, and nectary-associated ASVs were conserved against turnover in all eighteen tests. *T. angustula* retains both ancestral corbiculate symbionts, *Snodgrassella* and *Gilliamella*, each as a lineage 96-97% identical to *Apis mellifera* counterpart. Genera characteristic of bee guts made up 69-77% of two of the three nectary communities, *Snodgrassella* alone reaching 29-47%, so nectary libraries from open flowers are not independent environmental samples.

## Introduction

The gut microbiota of corbiculate bees, the clade comprising honey bees (*Apis*), bumble bees (*Bombus*), stingless bees (Meliponini) and orchid bees (Euglossini), is usually described by extrapolation from *Apis mellifera* [1–3]. In that species, five to eight bacterial phylotypes account for almost the entire gut community: *Snodgrassella*, *Gilliamella*, *Bombilactobacillus* (Firm-4), *Lactobacillus* (Firm-5) and *Bifidobacterium*, with *Frischella*, *Bartonella* and *Bombella* present less consistently [1,4]. These bacteria are acquired socially within the hive [5]. The gut community breaks down dietary carbohydrates, including the pectin of pollen walls [6], degrades recalcitrant plant secondary metabolites such as flavonoids [7], and contributes to immune function and protection against pathogens [8]. The consistency of this arrangement has shaped expectations for host-microbe associations across the wider clade [1–3].

Stingless bees (Apidae: Meliponini) do not meet those expectations uniformly. Across Neotropical bees the shared social core appears fragmented, with strong species-level effects, and the socially associated taxa that are present show unexpectedly high sequence variation [9]. Several *Melipona* species have lost *Snodgrassella* and *Gilliamella* altogether and maintain a core built instead on *Lactobacillus*, *Bifidobacterium* and *Bombella* [10–12]. Others retain the classical phylotypes but carry deeply divergent lineages of them [13,14]. Comparative metagenomics across *Apis* species similarly finds symbiont gains, losses and replacements to be common [15]. Because the tribe spans the full range from retention to loss of ancestral symbionts, the community structure of any given meliponine species has to be measured rather than assumed.

Three questions about these communities remain open. The first is how stable they are over short intervals. Most surveys sample once, so how much a colony’s gut community changes over weeks is largely unknown. The few longitudinal studies report movement in both composition and abundance: foragers followed after colony relocation lost *Snodgrassella* while *Zymobacter* expanded [16], and declining colonies shifted alongside their pollen diet [17]. Where the core itself has been tracked it has been reported to persist, with *Tetragonula carbonaria* retaining its core through hive transplantation [18]. Whether abundance can move substantially while membership holds has not been tested directly in a meliponine.

The second is whether any such movement is shared between colonies. In *A. mellifera* the core gut symbionts are acquired from nurse workers and from their fecal material; exposure to hive components, or to oral trophallaxis alone, does not establish them [5]. The equivalent routes in stingless bees are less well characterized. Social transmission of that kind can produce colony-specific communities. Hall et al. [16] found exactly that at the beginning, and then found the differences between colonies collapsing after the colonies were moved to a new site. Whether colonies at a single site carry distinguishable gut communities have not been tested in a meliponine.

The third question is how much the gut community owes to the plants the bees forage on. Nectar is not sterile: it carries its own bacterial community, shaped by conditions few bacteria tolerate:high sugar, low nitrogen, and plant secondary metabolites [19–22]. Because many insect species feed at the same flowers, each flower acts as a shared surface where bacteria pass both ways, plant to insect and back [23,24]. Studies disagree on whether those bacteria then settle in the gut. Solitary bees acquire and deposit bacteria while foraging [25], whereas the crop community of *Apis* has been reported to be independent of the bacteria in nectar and on bee mouthparts [26].

*Tetragonisca angustula* (Latreille 1811) is a suitable system for all three questions. The species is distributed from Mexico to Argentina, exhibits generalist foraging behavior, though with marked pollen preferences [27,28], and tolerates urban settings. A national survey of Colombian meliponiculture recorded 25 reared species and found *T. angustula* in 57% of the colonies surveyed [29]. The species is reared for its honey and propolis, which inhibit *Staphylococcus aureus in vitro* [30]. Managed colonies are therefore available in numbers that allow repeated sampling under known conditions. Despite that accessibility, no published work has yet characterized the gut microbiota of any Colombian stingless bee. Here we profiled the V4 region of the 16S rRNA gene in pooled worker guts from ten *T. angustula* colonies at two time points one month apart, together with floral nectaries from the three plant species dominating the colonies’ pollen stores. Our first aim was descriptive: to establish which bacteria occupy the gut of this species, at what abundance, and how closely they resemble the symbionts described from *Apis*, since no such baseline exists for *T. angustula* in Colombia or for any Colombian stingless bee. Against that baseline we then addressed the three questions above. We asked, first, whether gut communities change measurably within one month and whether any change is driven by richness or by redistribution of abundance among resident taxa; second, whether such change is colony-specific or shared across hives; and third, whether it reflects acquisition of bacteria present in visited floral nectaries. *T. angustula* retains both ancestral corbiculate symbionts in divergent form. The gut community did change within the month, but the change was a redistribution of abundance among resident taxa rather than a turnover of membership, was shared across all ten colonies rather than specific to any one, and was not explained by acquisition from the nectaries sampled.

## Materials and methods

### Ethics statement

This study used the stingless bee *T. angustula*, an invertebrate that falls outside Colombian and international regulations governing research on vertebrate animals, so approval from an institutional animal care and use committee was not required. The study was nonetheless reviewed and approved by the Research Ethics Committee (Comité de Ética en Investigación) of the University of Magdalena (Universidad del Magdalena), Colombia, in an ordinary session on 12 July 2018. Sampling removed ten workers per colony at each of the two time points, and the colonies were left otherwise intact. Sampling was carried out on the campus of Universidad del Magdalena, a public university, on land owned and administered by that institution, and the collection was authorized by the university. None of the three plant species sampled is listed as threatened or protected in Colombia, and no material was collected from a protected area.

Collection of bee and floral specimens was conducted under Framework Permit for Specimen Collection No. 1273 of 2013, issued by the National Environmental Licensing Authority (Autoridad Nacional de Licencias Ambientales, ANLA) of Colombia. Access to genetic resources and their derived products was authorized under Access to Genetic Resources Contract No. 317, dated 24 November 2021, between the University of Magdalena and the Ministry of Environment and Sustainable Development (Ministerio de Ambiente y Desarrollo Sostenible) of Colombia.

### Study site and sampling

Colonies of *T. angustula* were obtained from a meliponary on the campus of the Universidad del Magdalena, Santa Marta, Magdalena, Colombia (11° 13′ 24.26″ N, 74° 11′ 2.40″ W). Colonies were housed in AF-type rational hives (Ailton Fontana model), in a site shaded by trees, sheltered from wind and close to water. All colonies had been established at this site since 2016, approximately three years before the first sampling, and were neither relocated nor manipulated during the study. Ten colonies were chosen at random from approximately thirty colonies of comparable size, and the same ten were sampled at both time points.

Workers were sampled at two time points one month apart: 10 August 2019 (Time 1) and 10 September 2019 (Time 2). At each time point, returning foragers were collected at the nest entrance with a manual aspirator. Sampling was restricted to foragers at both time points; age within that group was not recorded, and workers were not otherwise separated by task. Bees were rinsed briefly in ultrapure water to remove adhering wax and honey, surface-sterilized in 70% ethanol and rinsed in sterile water. For each colony and time point, the complete digestive tract of ten workers, from esophagus to rectum and including the crop, was dissected under a stereomicroscope with sterile instruments and pooled to form one biological replicate, giving 20 gut libraries. Because the crop was included, the sampled community encompasses recently ingested nectar as well as resident gut bacteria. Pooled tracts were held in ultrapure water at −80 °C until extraction.

The three plant species dominating the colonies’ pollen stores were identified by palynological analysis of hive pollen stores, using a reference pollen collection assembled from flowering plants within a 500 m radius of the meliponary, which were identified in the field on the basis of morphological characters. Pollen was digested in KOH and mounted on slides; for each colony the uppermost stratum of five pollen pots was sampled and mounted as five slides, and 500 grains per slide were counted and identified against the reference collection. *Euphorbia milii*, *Mangifera indica* and *Tribulus cistoides* were the dominant types. All three are widely planted or naturalized in the study area and are unambiguous at the species level.

Floral nectaries of these three species were collected on 10 August 2019, concurrent with Time 1. For each species, two replicate pools were sequenced, each from a separate plant individual growing within 500 m of the meliponary. Flowers were open and freely accessible to visitors; none were bagged, so the nectary communities reflect post-visitation rather than pristine floral conditions. Nectar-secreting tissue was located on the cyathium in *E. milii*, on a receptacular disc in *M. indica*, and at the base of the stamens in *T. cistoides*. In each species the nectary-bearing tissue was excised whole; because the three floral structures differ, the tissue sampled is not strictly homologous across hosts. Samples were held at −80 °C until extraction.

### Meteorological data

Daily meteorological data were obtained from the automatic weather station Universidad Tecnológica - AUT (IDEAM code 0015015120), at 11° 13’ 23” N, 74° 11’ 9.30” W and 31 m elevation, about 210 m from the colonies. The station logs precipitation at 10-minute intervals and air temperature and relative humidity hourly. Records for 1 January 2018 to 31 December 2019 were downloaded from the Colombian open data portal [31] through its application programming interface and aggregated to daily values: precipitation as the daily sum, relative humidity and air temperature as daily means, and the daily minimum and maximum temperature as reported. Days without observations were retained as missing rather than set to zero. Precipitation totals for the sampling windows were placed as percentiles of every window of the same length in the two-year station record, using rolling windows advanced one day at a time; windows containing a day without station observation were excluded.

### DNA extraction and sequencing

Total genomic DNA was extracted with the DNeasy PowerSoil Kit (Qiagen) following the modifications of Rubin et al. [32] for insect tissue. Samples were thawed, centrifuged at 14,000 rpm at 4 °C and the supernatant removed to leave approximately 200 µL, then homogenized in 1.5 mL tubes with sterile plastic pestles. To each sample were added 500 µL PowerSoil bead solution, 60 µL solution C1 and 30 µL Proteinase K at 600 mAU/mL (Qiagen). Samples were mixed by inversion, incubated at 56 °C for 16 h, transferred with the full volume to a PowerBead tube, agitated at high speed and processed according to the manufacturer’s protocol. DNA was eluted in 100 µL solution C6 (10 mM Tris-HCl). Integrity was verified on 1% agarose gels, with no degradation observed, and DNA was quantified by loading 2 µL on a Quantus fluorometer with the QuantiFluor dsDNA System (Promega).

The V4 region was amplified with primers 515F (GTGCCAGCMGCCGCGGTAA) and 806R (GGACTACHVGGGTWTCTAAT). Library preparation and sequencing were performed by Novogene on an Illumina NovaSeq 6000 (2 × 250 bp, SP flow cell), with all 26 libraries pooled and sequenced on a single flow cell. Indexing was combinatorial rather than unique-dual: each index sequence was used by more than one library. Libraries were indexed in separate reactions and pooled before sequencing, so an index can only be acquired incorrectly after pooling, when free index-bearing oligos carried through cleanup prime on another library’s molecules during cluster amplification on the patterned flow cell. A read that acquires an incorrect index therefore still carries an index pair belonging to a real sample, and misassigned reads cannot be removed by index filtering. Misassignment was instead assessed by testing three predictions that lane-wide index hopping makes about the sequenced libraries: that plant organellar reads should be present in every gut library, that the hopping rate needed to account for bee-associated taxa in the nectary libraries should fall within rates reported for patterned flow cells, and that nectary libraries sharing fewer index sequences with gut libraries should carry a weaker bee-associated signal.

Blank reactions containing no template were amplified alongside the samples in every PCR batch and were run on an agarose gel; no blank produced a visible band, and none was submitted for sequencing. Extraction blanks and mock communities were not included, and no provider-level control data were returned with the raw reads. Reagent DNA introduced during extraction therefore cannot be quantified from the sequence data, which limits interpretation of the low-biomass nectary libraries in particular.

### Read processing and ASV inference

Primers were removed with cutadapt v5.0 [33]. Read pairs in which a primer could not be identified in either mate were discarded (--discard-untrimmed, --pair-filter=any). Reads were then passed through fastp v0.23.4 [34] for adapter detection and read accounting, with quality filtering disabled so that filtering was performed once, in DADA2.

Amplicon sequence variants (ASVs) were inferred with DADA2 v1.40.0 [35] in R v4.6.0 [36]. Each read was first truncated at the first base scoring 2 or lower, then to a fixed length of 220 bp (forward) or 200 bp (reverse), and reads falling short of those lengths were discarded. Reads containing any ambiguous base, reads with more than two expected errors, and reads matching the PhiX spike-in were then removed (truncQ = 2, truncLen = c(220, 200), maxN = 0, maxEE = c(2, 2), rm.phix = TRUE). These lengths leave approximately 167 bp of overlap for a 253-nt amplicon. Libraries retaining 20 or fewer reads after filtering would have been excluded; the smallest retained 144,827 reads, so none approached that threshold. All 26 libraries were processed in one batch, so the error model was learned across the full set; sequence inference itself was performed per sample (pool = FALSE). Sequencing error rates are a property of the run rather than of the samples, and all libraries were sequenced on a single flow cell, so one model applies to guts and nectaries alike. Errors introduced before sequencing, such as PCR substitutions, are not addressed by this step. Paired reads were merged, chimeras removed de novo with the consensus method, and ASVs collapsed with collapseNoMismatch where a shorter sequence was an exact substring of a longer one.

Taxonomy was assigned with the DADA2 naive Bayesian classifier against SILVA nr99 v138.2 [37] at a bootstrap threshold of 50, the DADA2 default and the setting recommended for amplicons shorter than 250 bp, followed by exact-match species assignment. To test how far the genus-level calls depend on that threshold, the assignment was repeated at a bootstrap threshold of 80 and the two sets of calls were compared ASV by ASV, recording for each ASV whether the genus call was retained, withdrawn or changed. Genus-level assignments for the dominant and core ASVs were then checked independently by BLASTN against the NCBI core nucleotide database, using the full 253-nt V4 sequence of each variant.

Tables were combined in phyloseq v1.56.0 [38]. ASVs were retained only if assigned to Bacteria with a non-missing phylum; mitochondrial and chloroplast ASVs were removed. Where an ASV had no genus assignment in the SILVA taxonomy, the label in the composition plots gives the nearest rank that was assigned, using microViz v0.13.0 [39].

### Statistical analysis

All analyses were conducted in R. Multiple testing was controlled with the Benjamini-Hochberg procedure [40] within each family of tests. Families were defined as: the five alpha-diversity indices; the three colony-effect tests across distance metrics; the four gut-to-nectary convergence targets in the primary analysis and the three host plants within each sensitivity analysis; the ASVs tested for differential abundance; and the eighteen turnover-enrichment tests. The test statistic of the Wilcoxon signed-rank test is reported as V, the sum of the ranks of the positive differences; with ten colonies V ranges from 0 to 55, and values at either extreme mean that almost every colony moved in the same direction. Where a paired Wilcoxon signed-rank test on ten colonies is reported, the smallest attainable two-sided p-value is 2/1024 = 0.00195, and values at that floor are reported as such rather than as precise estimates.

Alpha diversity (observed ASVs, Shannon, Simpson, inverse Simpson, Pielou J’) was computed on unrarefied counts and compared between time points with paired Wilcoxon signed-rank tests, pairing gut samples by colony. Bacterial read counts were tested identically to confirm that diversity differences were not depth artifacts. Faith’s phylogenetic diversity [41] was computed with picante v1.8.2 [42]. ASV sequences were aligned with DECIPHER v3.8.0 [43], a neighbor-joining tree was inferred from maximum-likelihood distances (dist.ml) in phangorn v2.12.1 [44], and the tree was midpoint-rooted. Gut and nectary alpha diversity were compared with unpaired Wilcoxon rank-sum tests restricted to Time 1 guts so that each colony contributed once; the statistic of that test is reported as W.

Beta diversity used Bray-Curtis dissimilarity on relative abundances, and weighted and unweighted UniFrac [45,46] on the same tree, which is provided as S1 Dataset. Because that tree is a neighbor-joining tree of 253-nt sequences, its deep branching order is weakly supported, and unweighted UniFrac depends on that branching order more than the other two metrics. PERMANOVA [47], whose test statistic F is a pseudo-F ratio computed from distances rather than from raw variances, was fitted in vegan v2.7-3 [48] with 9,999 free permutations, 999 restricted permutations where the restricted scheme was used, and complete enumeration (719 permutations) for the nectary-by-host model, whose smallest attainable p is therefore 0.0014. Time point and colony were fitted as separate one-term models rather than as a single multi-term model, because with ten colonies and 20 samples the two-term model has one residual degree of freedom and its R² is not interpretable; sequential models in both orders are reported in the supplement. For the time-point term, permutations were restricted to exchanges within colony using an explicit permutation matrix that swaps the two samples of a colony independently with probability 0.5, which respects the paired design. Homogeneity of dispersion was tested with betadisper and permutation [49] for time point only; dispersion tests by colony and by plant species were not performed because n = 2 per group makes the within-group variance zero and the statistic degenerate.

Compositional change within each colony was partitioned into turnover and nestedness components following Baselga [50], computed directly from the shared, lost and gained ASV counts of each colony pair. Colony fidelity was tested by comparing within-colony and between-colony Bray-Curtis distances spanning the two time points, and by ranking each colony’s own Time 2 sample among all Time 2 samples. To distinguish real colonization and loss from detection stochasticity, ASVs present at Time 1 but not Time 2 were classed as lost, those present at both as retained, and those present only at Time 2 as gained. The Time 1 read count of lost ASVs was compared with that of retained ASVs by Mann-Whitney test. Because the question was whether ASVs disappear from near the detection floor rather than whether the two groups differ in any direction, the test was one-sided, with lost ASVs carrying fewer reads as the alternative hypothesis.

The core microbiota was defined as ASVs above 0.1% relative abundance in more than 80% of samples, that is, in at least 17 of the 20 gut libraries, or in 9 of the 10 libraries of a single time point (detection > 0.001, prevalence > 0.8). The core was computed for all gut samples together and separately at each time point, so that stability of the core was tested rather than assumed.

Differential abundance between time points was assessed under four frameworks, restricted to ASVs present in at least 16 of the 20 gut samples. DESeq2 v1.52.0 [51] fitted a negative binomial model with colony as a blocking term, taking size factors from non-zero counts only, because most ASVs carry at least one zero, and estimating dispersion by a local fit rather than the parametric default (type = “poscounts”, fitType = “local”). A paired t-test was applied to centered log-ratio values, in which every count is divided by the geometric mean of all counts in its own sample and then log-transformed, so that samples are compared as ratios rather than as absolute abundances. ANCOM-BC2, as implemented in ANCOMBC v2.14.0 [52], fitted time point as a fixed effect and colony as a random effect, and applied its own prevalence filter retaining ASVs found in more than half the samples (fix_formula = “TimePoint”, rand_formula = “(1 | Colony)”, prv_cut = 0.5). ALDEx2 v1.44.0 [53] generated 128 Monte Carlo instances per sample from a Dirichlet distribution of the counts, converted each to centered log-ratio values and applied a paired t-test. ALDEx2 was run twice, once using all ASVs as the reference for the log-ratio and once using only those of intermediate variance, which prevents a few dominant taxa from setting the reference (mc.samples = 128, denom = “all” and “iqlr”, paired.test = TRUE). A result is reported as supported only where the direction of change agrees across frameworks, and the frameworks reaching FDR significance are named. Genus- and order-level abundances were summed across the constituent ASVs within each library, expressed as a percentage of that library’s reads, and compared between time points by paired Wilcoxon signed-rank test with colony as the pairing unit. Because relative abundances are constrained to sum to one, a taxon can rise as a percentage of all reads without rising relative to the rest of the community; each comparison was therefore repeated with the two most abundant genera removed from the denominator.

Indicator species analysis asked whether any genus was consistently associated with one time point. The analysis used the group-size-corrected indicator value index of De Cáceres and Legendre [54], which scores a taxon by how far its abundance and its occurrence are concentrated in one group, with significance from 999 permutations and Benjamini-Hochberg correction, on counts agglomerated to genus level (func = “IndVal.g”, nperm = 999).

Gut-nectary overlap was quantified as the number of shared ASVs and the fraction of gut reads they carry. Convergence was measured as the mean Bray-Curtis distance from each gut sample to the nectaries of a given plant, compared between time points by paired Wilcoxon test. Because the nectaries were sampled only at Time 1, this reference is fixed and any change reflects movement of the gut communities. Microbial source tracking used FEAST [55] under two hypotheses: Time 1 guts as sources for nectaries, and nectaries as sources for guts. Rarefaction depth was set explicitly to the minimum library size within each analysis rather than left at the default.

Compositional turnover was tested for a floral origin by asking whether the ASVs gained between the two time points were disproportionately ASVs also found in the nectaries. Each ASV was classified as retained, lost or gained between the Time 1 and Time 2 gut pools, and the classification was repeated at three thresholds for calling an ASV present: detection in at least 1, 2 or 3 of the 10 colonies. For each plant species, one-sided Fisher exact tests were then applied in both directions, testing whether nectary-associated ASVs were over-represented or under-represented among the gained ASVs and among the lost ASVs.

The change in gut-to-nectary Bray-Curtis distance was attributed to individual ASVs. Each ASV was assigned half the absolute difference between its relative abundance in the gut and its relative abundance in the nectary, a quantity that sums across ASVs to the Bray-Curtis distance itself when both profiles sum to one. Convergence was then recomputed three times to test how far it depended on particular taxa: after removing all bee-associated genera, after adding to the bee-associated set a single Orbaceae variant that carries no genus assignment, and after removing the three ASVs contributing most to the distance change. Profiles were renormalized after each removal. FEAST was rerun on the same dataset with bee-associated genera removed. The taxa treated as bee-associated were fixed in advance and comprise the corbiculate bee gut symbionts described in the literature, the nectar- and honey-associated *Acetobacteraceae*, *Zymobacter* and the Orbaceae variant, each of which is named in S1 Text.

Two analyses that readers may expect were not performed, for reasons that follow from the design rather than from the outcome. Good’s coverage and Chao1 are not reported as evidence of complete sampling. Both are computed from the number of ASVs seen exactly once in a sample, and DADA2 does not infer such singletons, so Good’s coverage is 1 and Chao1 returns the observed richness in essentially every library; neither quantity carries information about sampling completeness here. Co-occurrence networks were not constructed either, because correlation-based network inference requires more samples than taxa, and this study has ten samples per time point against hundreds of bacterial genera.

## Results

### Sequencing and read processing

The 26 libraries yielded 159,428 to 178,447 input read pairs (mean 168,836) and 3,702,306 non-chimeric reads in total, with a mean of 142,396 ± 8,633 non-chimeric reads per library and a minimum of 123,061 (S1 Table). Bacterial read counts after removal of organellar and non-bacterial ASVs ranged from 121,821 to 154,884 in gut libraries but from 261 to 76,413 in nectary libraries. The smallest, Tcis-P02, is one of the two *Tribulus cistoides* replicates. Bacterial read counts did not differ between time points (p = 0.695). Observed richness reaches its asymptote below the depth sequenced in every library except Tcis-P02 (S4 Fig).

Bacterial recovery differed sharply between sample types (S1 Fig). On average, 99.08% of the non-chimeric reads in a gut library were bacterial, with 0.68% chloroplast and 0.23% mitochondrial. In nectary libraries the averages were 18.36% bacterial, 62.60% chloroplast and 19.04% mitochondrial. The chloroplast fraction differed among the three plants, at 77.4% in *E. milii*, 67.3% in *T. cistoides* and 43.1% in *M. indica*.

Filtering to bacterial variants left 624 of the 691 ASVs inferred, and those 624 are the set used in every analysis that follows (S4 Table). The 67 removed were 33 unassigned at phylum level or outside Bacteria, 21 chloroplast and 13 mitochondrial. Bacterial richness ranged from 61 to 149 ASVs per gut library and from 18 to 67 per nectary library.

The sampling interval spanned the first rainfall above 10 mm in nine months (Fig 1). Between 1 November 2018 and 14 August 2019 the station recorded 41.0 mm over 287 days, including an unbroken run of 175 days below 1 mm from 1 January to 24 June 2019, and no day reached 10 mm after 2 November 2018. Between the two samplings 66.5 mm fell, of which 50.4 mm came on 15 to 17 August: 76% of the interval total, the 97th percentile of all three-day windows in the two-year record, with 32.3 mm on 17 August alone. Daily mean relative humidity rose from 64.1% over 10 to 14 August to 82.9% over 15 to 17 August, and daily maximum temperature fell from 36.5 °C to 31.3 °C across the same days.

**Fig 1.**
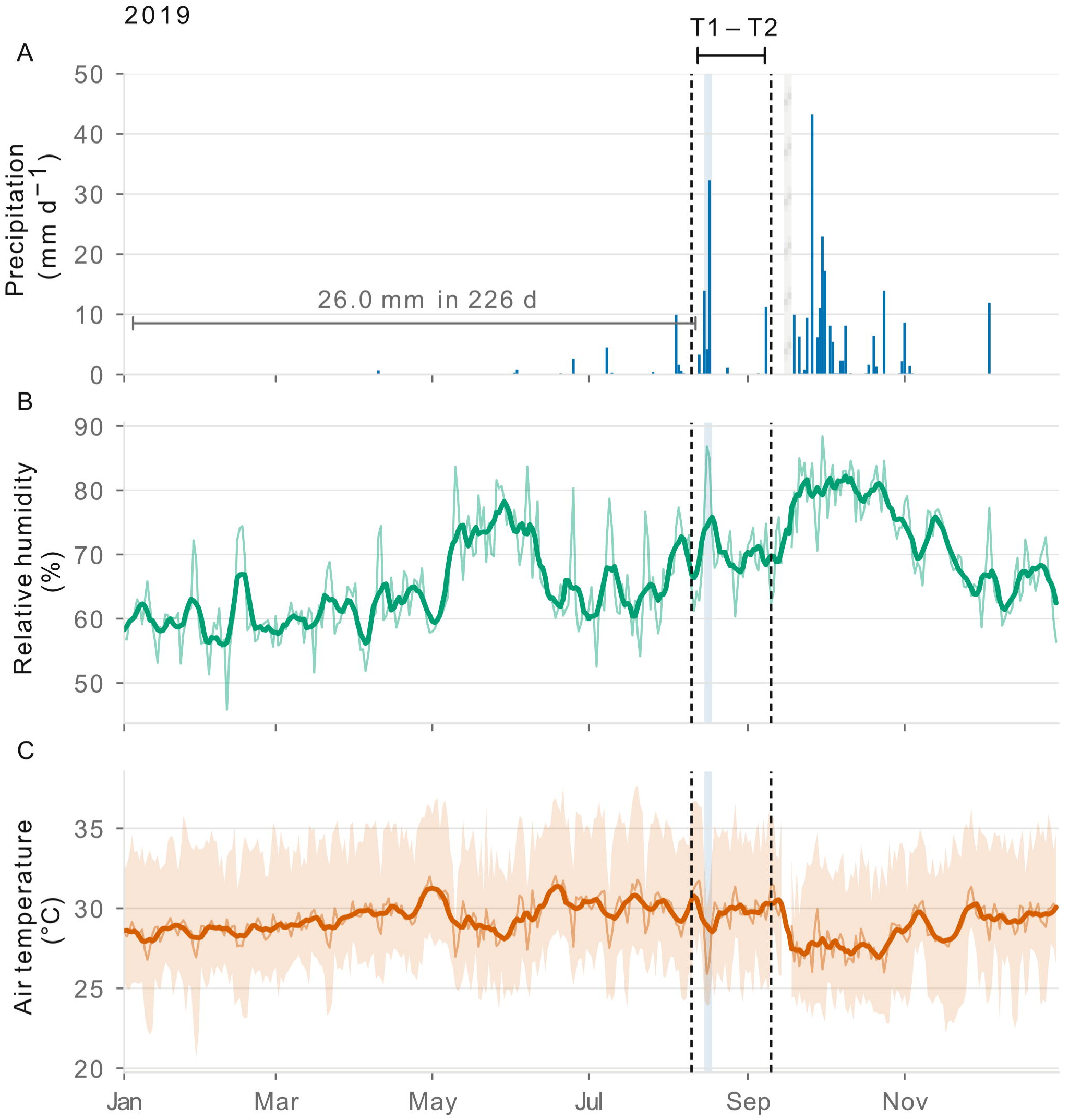
Meteorological conditions at the study site during 2019. Daily precipitation (A), relative humidity (B) and air temperature (C). Dashed vertical lines mark the two sampling dates, T1 on 10 August and T2 on 10 September 2019, and the bracket above panel A spans the interval between them. The blue band marks the rainfall event of 15 to 17 August; the grey band marks 15 to 17 September, the only days without station observations. The horizontal bracket within A spans 1 January to 14 August 2019, over which 26.0 mm fell in 226 days. In B and C the thin line is the daily value and the thick line a 7-day centered mean; the shaded band in C spans the daily minimum and maximum. Automatic weather station Universidad Tecnológica - AUT (IDEAM code 0015015120), Santa Marta, Magdalena, Colombia.

### The gut community: dominant taxa, core and non-core

Across all twenty gut libraries, *Snodgrassella* was the most abundant genus (46.08% of gut reads), followed by *Zymobacter* (16.33%), *Bombilactobacillus* (8.88%), *Limosilactobacillus* (5.92%) and *Arsenophonus* (4.22%) (Fig 2A). These five genera together carried 81% of gut reads. *Pseudomonadota* and *Bacillota* accounted for almost all of the community at phylum level.

**Fig 2.**
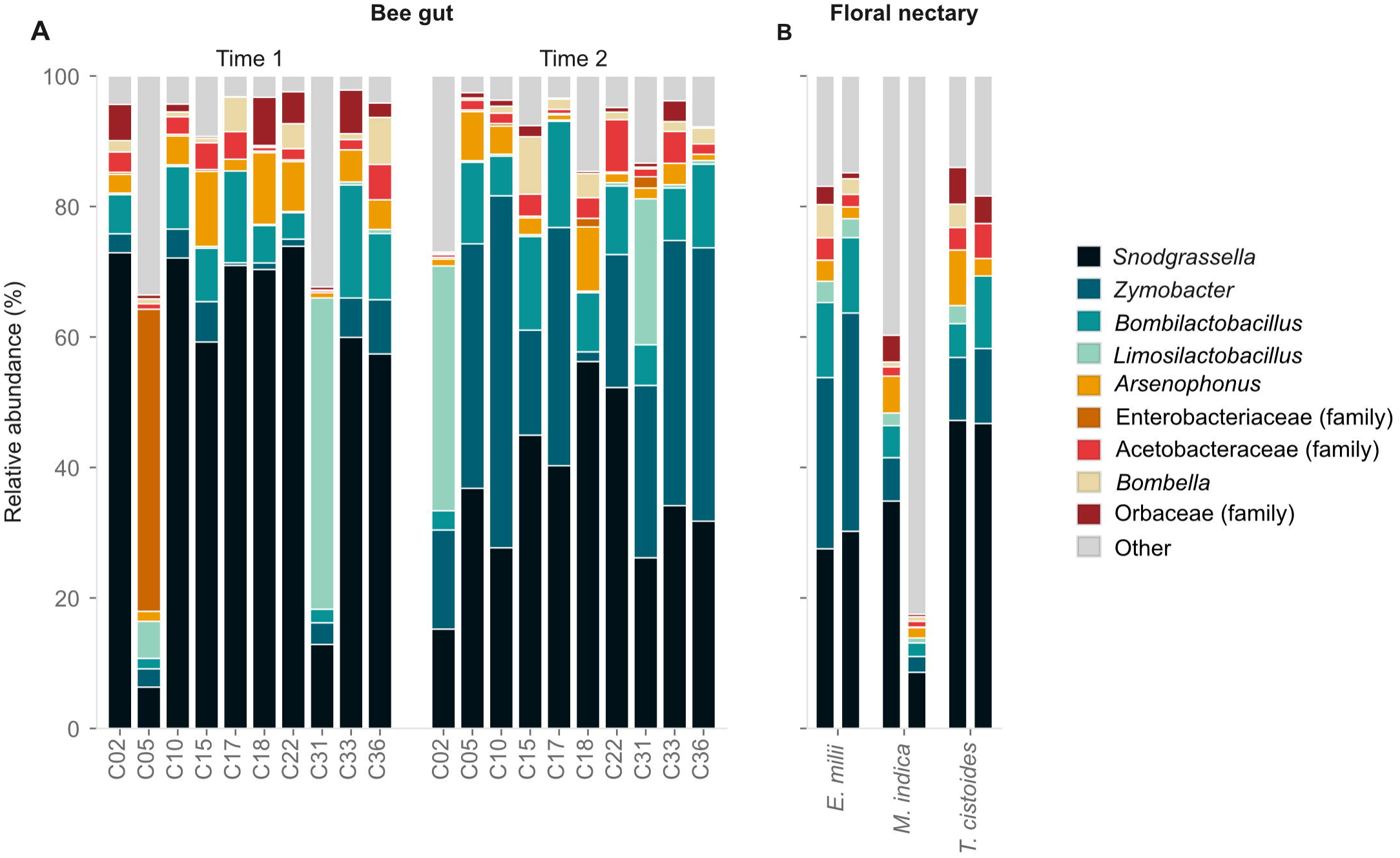
Genus-level composition. Relative abundance of the nine most abundant gut genera, with all remaining taxa pooled as “Other”, for the 20 bee gut libraries (A) and the six floral nectary libraries (B). Labels ending in “(family)” denote ASVs unassigned at genus level.

The core microbiota, defined as the ASVs exceeding 0.1% relative abundance in more than 80% of the 20 gut samples, comprised nine ASVs: *Snodgrassella*, two *Zymobacter*, *Bombilactobacillus*, *Limosilactobacillus*, *Arsenophonus*, *Bombella*, an unassigned *Acetobacteraceae* and an unassigned *Orbaceae* (Table 1). These nine carried 85.8% of gut reads between them.

**Table 1.** The core gut microbiota and the divergence of each variant from its nearest named relative. An ASV counts as core where it exceeds 0.1% relative abundance in more than 80% of the libraries considered: nine variants meet the criterion across all twenty gut libraries (All) and two meet it at Time 2 only (T2). Nearest relatives come from BLASTN against the NCBI core nucleotide database on [date], using the full 253-nt V4 region, with 100% query coverage in every case; uncultured entries are excluded from the two identity columns, and an empty cell means no second genus appeared among the fifty closest hits. Genus at bootstrap 80 gives the assignment returned by the DADA2 naive Bayesian classifier against SILVA nr99 v138.2 at that threshold, where *withdrawn* marks a call made at the threshold of 50 used throughout and lost at 80, and *unassigned* marks a variant with no call at either threshold. Mean % of gut reads is the mean across the twenty gut libraries of the percentage of bacterial reads each variant carries in a library, not the percentage of the pooled gut read total.

| **ASV** | **Family** | **Genus** | **Nearest named relative** | **Identity (%)** | **Nearest other genus in top 50 hits** | **Identity (%)** | **Genus at bootstrap 80** | **Core** | **Mean rel. %** |
|---|---|---|---|---|---|---|---|---|---|
| ASV_1 | Neisseriaceae | *Snodgrassella* | *Snodgrassella alvi* (wkB2, Amel02, Amel06) | 97.2 | none |  | withdrawn | All | 46.067 |
| ASV_2 | Halomonadaceae | *Zymobacter* | *Zymobacter palmae* (ATCC 51623, NBRC 102412) | 98.4 | *Halotalea alkalilenta* | 97.63 | withdrawn | All | 8.944 |
| ASV_3 | Lactobacillaceae | *Bombilactobacillus* | *Bombilactobacillus thymidiniphilus* | 98.43 |  |  | *Bombilactobacillus* | All | 8.879 |
| ASV_6 | Halomonadaceae | *Zymobacter* | *Zymobacter palmae* | 98.02 | *Halotalea alkalilenta* | 97.23 | *Zymobacter* | All | 6.484 |
| ASV_9 | Lactobacillaceae | *Limosilactobacillus* | *Limosilactobacillus fermentum* | 100 | *Lactiplantibacillus* plantarum, | 100 | *Limosilactobacillus* | All | 4.666 |
| ASV_7 | Morganellaceae | *Arsenophonus* | *Arsenophonus nasoniae* | 94.47 | none |  | withdrawn | All | 4.219 |
| ASV_12 | Acetobacteraceae | Acetobacteraceae (family) | *Aristophania vespae* | 98.02 | *Gluconobacter oxydans* | 95.65 | unassigned | All | 2.542 |
| ASV_14 | Acetobacteraceae | *Bombella* | *Bombella favorum* | 100 |  |  | *Bombella* | All | 2.13 |
| ASV_15 | Orbaceae | Orbaceae (family) | *Gilliamella* sp. AnaM5 | 98.4 | none |  | unassigned | All | 1.911 |
| ASV_22 | Halomonadaceae | *Zymobacter* | *Zymobacter palmae* | 98.02 | *Halotalea alkalilenta* | 97.23 | *Zymobacter* | T2 | 0.672 |
| ASV_29 | Lysobacteraceae | Lysobacteraceae (family) | *Xanthomonas maliensis* | 96.05 | *Pseudoxanthomonas winnipegensis* | 95.65 | unassigned | T2 | 0.225 |

The closest database relative of each of the three is a clone from a single survey of gut communities across the corbiculate bees [56]: ASV\_1 matches clone KU571915 at 99.2%, ASV\_15 matches KU571946 at 99.2%, and ASV\_2 matches KU571968 at 98.4%. In every case the nearest relative is bee-derived and closer than any named isolate.

Beyond the core, 550 ASVs were detected in guts, carrying 14.2% of gut reads on average, 16.1% at Time 1 and 12.2% at Time 2. Abundance was unevenly distributed in this fraction. Four ASVs exceeded 1% mean relative abundance and carried 6.2% of gut reads between them; 21 more fell between 0.1% and 1% and carried a further 6.0%; and the remaining 525 carried 2.0% in total, 481 of them below 0.01% each. At phylum level the non-core fraction was dominated by *Pseudomonadota* (7.7% of gut reads across 208 ASVs) and *Bacillota* (6.1%, 201 ASVs), with *Bacteroidota* (0.25%, 84 ASVs) and *Actinomycetota* (0.11%, 24 ASVs) contributing little.

Four non-core ASVs were nonetheless detected in every gut library: *Lacticaseibacillus* ASV_17 (1.28% mean relative abundance), an unassigned *Erwiniaceae* ASV_20 (1.10%), *Acinetobacter* ASV_11 (0.36%) and *Fructobacillus* ASV_34 (0.15%), together 2.9% of gut reads. These four ASVs fall outside the core by abundance rather than by absence. *Lacticaseibacillus* ASV_17 occurs in all twenty libraries but exceeds the 0.1% threshold in only ten of them, and *Acinetobacter* ASV_11 in thirteen. The core definition used here therefore separates consistently abundant residents from taxa that are consistently present but variable in abundance; both belong to the resident community.

### The dominant and core variants are divergent from their nearest named relatives

Raising the classifier bootstrap threshold from 50 to 80 left some ASVs with no genus assignment and moved none to a different genus; a call made at 50 and absent at 80 is termed withdrawn throughout. At the default threshold of 50, 405 of the 624 bacterial ASVs received a genus-level assignment; at 80, 332 did. No ASV was assigned to a different genus at the stricter threshold, so every difference was a withdrawn call rather than a conflicting one (). The withdrawals fell on abundant ASVs: *Snodgrassella* ASV_1, *Zymobacter* ASV_2 and *Arsenophonus* ASV_7 lost their genus calls and together carry 59.2% of gut reads, while the *Zymobacter* call was retained at the stricter threshold for the less abundant ASV_6 and ASV_22 (Table 1).

*Snodgrassella* ASV_1, *Zymobacter* ASV_2 and the unassigned *Orbaceae* variant ASV_15 are each divergent from every named relative in the NCBI core nucleotide database (Table 1). That divergence explains the withdrawn genus calls, and for ASV_15 the absence of any call at either threshold. *Snodgrassella* ASV_1 is 97.2% identical to the *S. alvi* reference genomes of *A. mellinera* origin, and no genus other than *Snodgrassella* appears among its fifty closest matches. ASV_15 matches *Gilliamella* sp. AnaM5 at 98.4% and *Gilliamella apicola* at 96.1%, and every named match among its closest relatives is a *Gilliamella*. *Zymobacter* ASV_2 matches the *Zymobacter palmae* type strains ATCC 51623 and NBRC 102412 at 98.4%, with the next-nearest named genus, *Halotalea alkalilenta*, at 97.6% and *Carnimonas bestiolae* at 96.4%.

The closest database relative of each of the three is a clone from a single survey of gut communities across the corbiculate bees [56]: ASV_1 matches clone KU571915 at 99.2%, ASV_15 matches KU571946 at 99.2%, and ASV_2 matches KU571968 at 98.4%. In every case the nearest relative is bee-derived and closer than any named isolate.

### Richness did not change, but evenness increased

Observed richness was indistinguishable between time points (89.6 ± 24.1 versus 93.7 ± 27.0 ASVs; V = 28.5, p = 0.949), as was Faith’s phylogenetic diversity (4.776 versus 4.865; p = 0.492). Every evenness-weighted index increased (Fig 3): Shannon 1.505 ± 0.411 to 2.002 ± 0.292 (V = 1, p = 0.0039, BH-adjusted 0.0049), Simpson 0.574 ± 0.129 to 0.770 ± 0.064, inverse Simpson 2.64 to 4.68, and Pielou J’ 0.334 ± 0.075 to 0.443 ± 0.041 (V = 0, p = 0.00195, BH-adjusted 0.0033 for all three). Every index is given per library, for all 26 libraries, in S5 Table.

**Fig 3.**
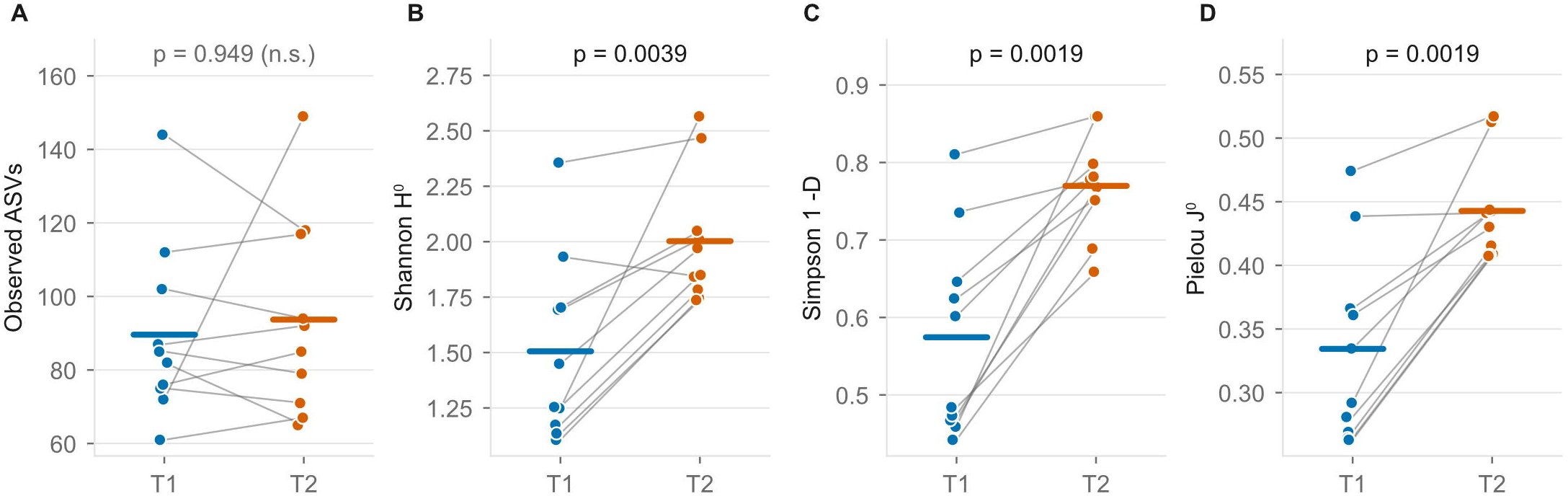
Alpha diversity of bee gut communities at the two time points. Observed ASVs (A), Shannon (B), Simpson (C) and Pielou J’ (D). Points are the ten colonies, connected within colony; horizontal bars are group means. p-values are from paired Wilcoxon signed-rank tests. Guts were richer than nectaries at Time 1 (W = 55, p = 0.0047) but not more diverse once abundance was weighted (Shannon W = 12, p = 0.056). Nectary alpha diversity did not differ among the three plant species (Kruskal-Wallis p = 0.156).

### Composition shifted with time, not with colony

Bray-Curtis composition differed between time points (F = 4.52, R² = 0.201, p = 0.004 under colony-restricted permutation; p = 0.0038 unrestricted), with homogeneous dispersion (p = 0.916), indicating a shift in centroid rather than a change in variability (Fig 4A). Colony identity explained no significant variation (F = 1.06, R² = 0.488, p = 0.378); the large R² reflects the nine degrees of freedom the colony term consumes rather than a strong effect, and per degree of freedom the term explains no more than the residual. Weighted UniFrac gave the same result (paired p = 0.007). Unweighted UniFrac showed no time effect (p = 0.993 restricted, 0.983 unrestricted) and a nominal colony effect (F = 1.22, R² = 0.524, p = 0.0494) that does not survive correction across the three colony tests.

**Fig 4.**
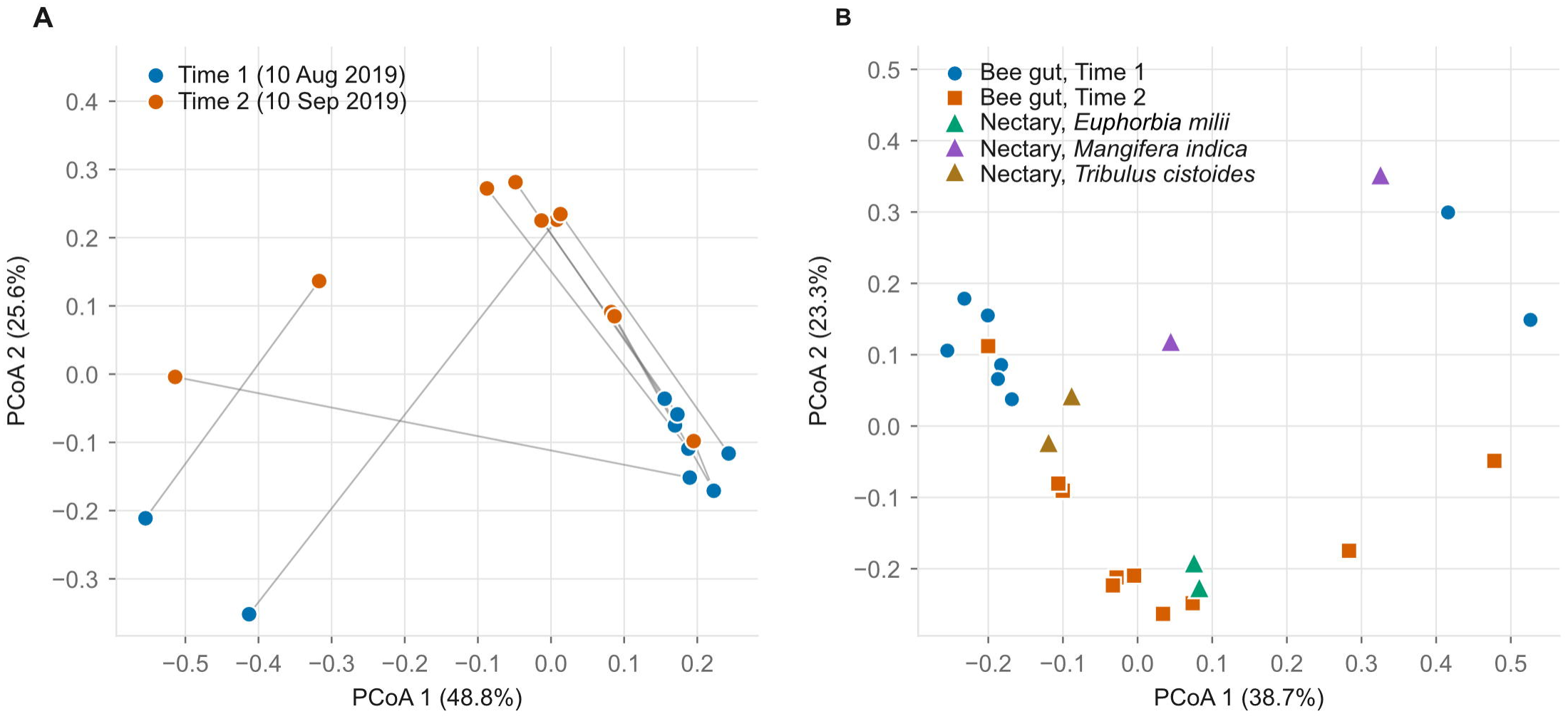
Ordination of bacterial communities. (A) Principal coordinates analysis of Bray-Curtis dissimilarity among bee gut samples, colored by time point, with the two samples of each colony connected. (B) Principal coordinates analysis of all 26 libraries. Percentages are variance explained by each axis.

Direct tests of colony fidelity were negative. Within-colony distances spanning the two time points (mean 0.472) were not smaller than between-colony distances (0.514; W = 388, p = 0.240), and a colony’s own Time 2 sample was its nearest Time 2 sample in only 1 of 10 cases (mean rank 5.00 against a chance expectation of 5.5; p = 0.611).

Gut and nectary communities were distinct at Time 1 (F = 2.73, R² = 0.163, p = 0.023; dispersion p = 0.621; Fig 4B). Nectary communities did not separate significantly by host plant (R² = 0.752, p = 0.067; all pairwise p = 0.333), a result limited by two replicates per species. Both results were recomputed without Tcis-P02 and without either *T. cistoides* library. Removing Tcis-P02 alone leaves one replicate of that species, so the by-host tests return no interpretable statistic. Removing both *T. cistoides* libraries gives alpha diversity by host at p = 0.333 and the by-host PERMANOVA at R² = 0.729, p = 0.333, while the gut-nectary separation moves to R² = 0.214, p = 0.019. All six nectary libraries are retained throughout (S3 Table).

### Turnover was confined to variants near the detection limit

Within-colony beta diversity was dominated by turnover rather than by nestedness: mean Sørensen dissimilarity 0.449, partitioned per colony and averaged as 0.395 turnover (88%) and 0.053 nestedness (12%) (Fig 5B). On average 50.9 ASVs were shared between a colony’s two samples, 38.7 lost and 42.8 gained, counts that sum to the observed richness means. The ASVs lost between time points were matched almost one for one by ASVs gained, so the number of ASVs present changed little while their identity changed.

**Fig 5.**
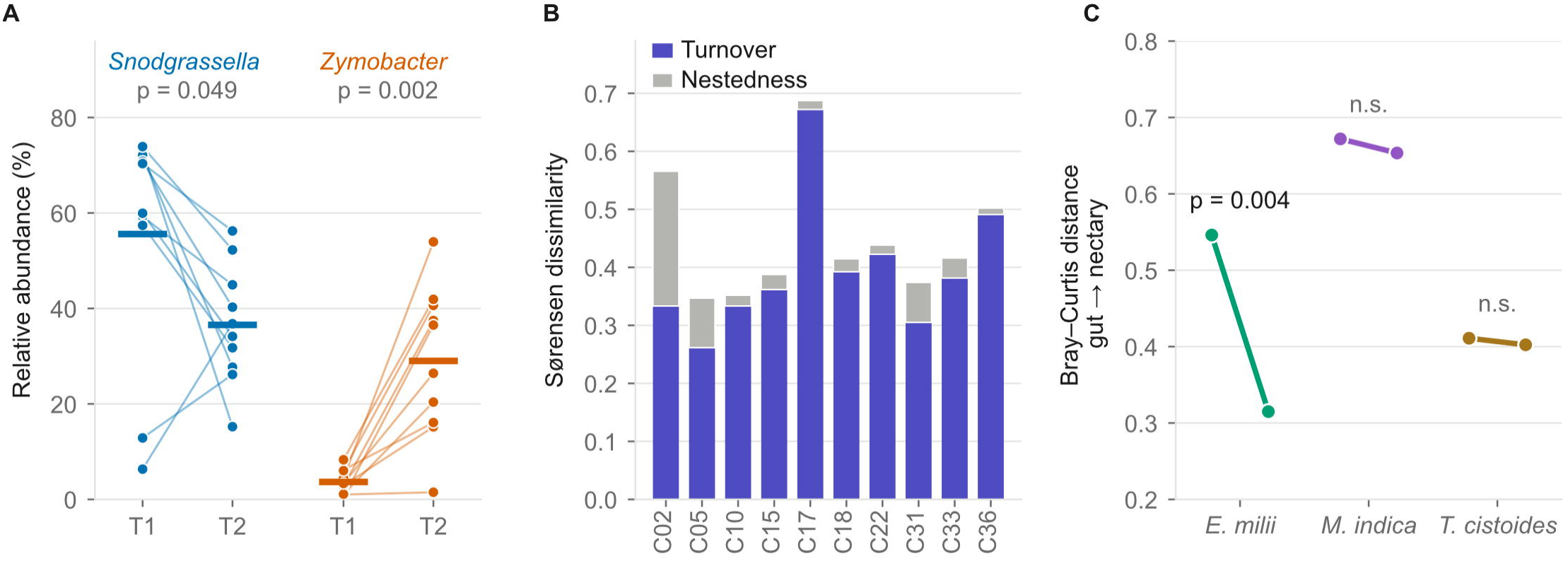
Drivers of the temporal shift. (A) Relative abundance of *Snodgrassella* ASV_1 and of *Zymobacter* (all ASVs summed) in each colony at the two time points; horizontal bars are group means. (B) Sørensen dissimilarity between a colony’s two samples, partitioned into turnover and nestedness. (C) Mean Bray-Curtis distance from gut samples to each plant’s nectaries at Time 1 (left point) and Time 2 (right point); lower values indicate greater similarity.

The ASVs gained or lost between the two samplings are those detected at the fewest reads. Of the 624 bacterial ASVs, 39 were present in at least 16 of 20 gut libraries and were tested for differential abundance; the remaining 585 were too sparse for that test, and 520 of them occurred in guts. Those sparse ASVs carried 8.0% of gut reads at Time 1 and 2.8% at Time 2, a difference not supported when colonies were paired (V = 26, p = 0.92) and driven by the single atypical library C05.1, and the number of sparse ASVs per library was unchanged (54.3 versus 55.9, p = 0.39). Within each colony, ASVs lost between sampling points were present at lower initial abundances than those retained, with a median of 6 reads against 74 at Time 1. The per-colony median was lower for lost ASVs in all ten colonies (paired Wilcoxon V = 0, p = 0.00195, the smallest value attainable with ten pairs). Of the lost ASVs, 43.7% had 5 or fewer reads, against 3.5% of the retained ones. Gained ASVs show the same profile in reverse, with a median of 8.5 reads at Time 2.

### A single *Zymobacter* population partially displaced the *Snodgrassella* dominance

Between the two time points, *Snodgrassella* fell from 55.60% to 36.55% of gut reads and *Zymobacter* rose from 3.65% to 29.01%. Lactobacillales as a whole moved from 15.75% to 19.82% (V = 18, p = 0.38), with the two dominant genera stable (*Bombilactobacillus* 7.87% to 9.88%; *Limosilactobacillus* 5.57% to 6.27%). Three minor lactic acid bacteria rose: an unassigned Lactobacillaceae from 0.15% to 0.75% (up in 7 of 10 colonies, p = 0.049), *Fructobacillus* from 0.11% to 0.52% (8 of 10, p = 0.0098) and *Vagococcus entomophilus* from 0.05% to 0.29% (9 of 10, p = 0.0039). Two of the remaining abundant residents did not rise: the Orbaceae variant moved from 2.93% to 0.89% (down in 6 of 10, p = 0.11) and *Bombella* from 2.16% to 2.10% (p = 0.77).

The *Zymobacter* increase was present in every colony (Fig 5A). Summed across its ASVs, *Zymobacter* rose in 10 of 10 colonies (3.65% to 29.01%, V = 0, p = 0.00195); *Snodgrassella* fell in 8 of 10 (p = 0.0488). Three individual *Zymobacter* ASVs each rose in all ten colonies (ASV_2, 2.09% to 15.80%; ASV_6, 1.34% to 11.63%; ASV_22, 0.14% to 1.21%; all p = 0.00195).

The four dominant *Zymobacter* variants come from separate genomes, not from multiple 16S gene copies of one genome. Of the nine ASVs assigned to *Zymobacter*, four carry essentially all reads (254,179, 183,964, 18,755 and 6,655 in guts) and the remaining five carry 34 reads in total. All four are 253 nt and differ from one another at two positions of the fragment, 29 and 116, by one or two nucleotides (99.21-99.60% identity), a similarity that 16S copies of one genome would also show. Copies of one genome cannot occur apart, because every cell carries all of them in the proportion the genome fixes. ASV_28 is absent from six gut libraries, among them Tang-C36.2, where the four variants together carry 57,452 reads and the 2.1% share ASV_28 holds elsewhere would predict about 1,200. The ratio of ASV_6 to ASV_2 ranges from 0.36 to 1.78 across the twenty gut libraries and inverts in Tang-C10.2, and ASV_22 is absent from Tang-C17.1. All four variants move in the same direction in every colony, so genus-level totals are used for inference.

Differential abundance testing gave a consistent direction across frameworks but differed in how many results reached significance. DESeq2 identified five ASVs at BH < 0.05: three *Zymobacter* (log fold change +2.30, +2.31, +2.34), an unassigned *Lactobacillaceae* (+2.76) and *Arsenophonus* (−1.43). The paired centered log-ratio t-test identified one (*Zymobacter* ASV_2, BH-adjusted p = 0.042). ANCOM-BC2 and ALDEx2 identified none. Among the ASVs reaching significance, no log fold change exceeded 2.8 in absolute value. Indicator species analysis at genus level (304 taxa) returned four genera with nominal p < 0.05 for time point and none after FDR correction, against the eight expected by chance among the 160 genera returning a p-value. Among the nectaries, two replicates of each of three plant species admit fifteen distinct partitions of the samples, so 0.185 is the smallest attainable p-value; the nineteen genera confined to a single plant species all return that value.

One entry in Fig 2A entry requires qualification. Mean unassigned *Enterobacteriaceae* fell from 4.77% to 0.46%, but this reflects a single library: colony C05 at Time 1 carried one *Enterobacteriaceae* ASV at 46.3% while all other Time 1 samples carried it at 0.30% or less. Across colonies the decline is not consistent (down in 4 of 10, p = 1.000), and it is not interpreted further. That library is atypical in two further respects, carrying *Snodgrassella* at 6.3% where all other Time 1 samples ranged from 12.9% to 73.9%, and bee-associated taxa, counting the Orbaceae variant ASV_15, at 17.8% where every other gut library ranged from 66.9% to 95.0%. Excluding the C05 pair does not alter any conclusion and strengthens one: Pielou J’ 0.323 to 0.443 (p = 0.0039), Zymobacter 3.75% to 28.07% (p = 0.0039), and Snodgrassella 61.07% to 36.52%, down in 8 of 9 colonies, p = 0.0078.

Core membership was fully retained across the interval: nine ASVs at Time 1 and eleven at Time 2, with all nine shared, none lost, and two gained (a third *Zymobacter* ASV and an unassigned Lysobacteraceae) (Table 1).

### Gut communities converged on the *E. milii* nectary profile through abundance shifts among resident ASVs

Of 559 ASVs detected in guts and 165 in nectaries, 100 were shared. These 100 represent 17.9% of gut richness but carry 96.6% of gut reads; ASVs unique to the gut carry the remaining 3.4%. Mean Bray-Curtis distance from gut samples to the *E. milii* nectaries fell from 0.546 to 0.315 (V = 54, p = 0.0039, BH-adjusted 0.016), while distances to *M. indica* (p = 0.695) and *T. cistoides* (p = 1.000) were unchanged, and the pooled distance to all nectaries changed only marginally (0.543 to 0.457, p = 0.084) (Fig 5C). The *E. milii* result is unchanged at p = 0.0039 when Tcis-P02 is removed and when both *T. cistoides* libraries are removed; the pooled distance gives p = 0.049 and p = 0.014 under those two exclusions. Because nectaries were sampled only at Time 1, this reference is fixed, so the gut communities moved toward the *E. milii* profile.

That convergence is not explained by acquisition of nectary bacteria. ASVs gained or lost from the gut between time points were not enriched for nectary-associated ASVs under any host plant at any prevalence threshold. The opposite held: all eighteen odds ratios fell below 1 (maximum 0.31), and the reciprocal one-sided tests showed significant depletion in every one of the eighteen after Benjamini-Hochberg correction, the strongest at p = 7.3 × 10⁻¹². ASVs shared between gut and nectary are therefore not the ones turning over; they are actively conserved. The share of gut reads held by each plant’s nectary ASV pool rose by a similar amount for all three plants (*E. milii* +4.6, *M. indica* +5.9, *T. cistoides* +4.7 percentage points; p = 0.846, 0.557, 0.846), with no host specificity.

Decomposing the distance change ASV by ASV identifies the source of that change (S2 Fig A). Three ASVs account for 75% of the change: *Snodgrassella* ASV_1, whose gut abundance fell from 55.6% toward the 28.9% present in the *E. milii* nectary, and *Zymobacter* ASV_2 and ASV_6, whose gut abundances rose from 2.1% and 1.3% toward the 18.2% and 9.7% present there. Six account for 90%, but the fourth is the Enterobacteriaceae variant confined to colony C05 at Time 1. Removing these three ASVs and renormalizing leaves no significant convergence toward the *E. milii* nectaries (0.557 to 0.469, raw p = 0.084, BH-adjusted 0.252; Table 2). The gut therefore reached proportions already present in that nectary by internal redistribution.

**Table 2.** Sensitivity of the gut-to-nectary convergence to the taxa included. Mean Bray-Curtis distance from each gut sample to the nectaries of a given plant species, paired by colony and compared between time points by Wilcoxon signed-rank test, whose statistic V is the sum of the ranks of the positive differences and ranges from 0 to 55 for ten colonies. Profiles were renormalized after each removal. The primary analysis is one family of four targets, the three host plants and the pooled nectary comparison; each sensitivity analysis is its own family of three host plants.

| **Taxa included** | **Target** | **Time 1** | **Time 2** | **V** | **p** | **BH-adjusted p** |
|---|---|---|---|---|---|---|
| All taxa | *E. milii* | 0.546 | 0.315 | 54 | 0.0039 | 0.0156 |
| All taxa | *M. indica* | 0.672 | 0.654 | 32 | 0.695 | 0.927 |
| All taxa | *T. cistoides* | 0.411 | 0.402 | 28 | 1.000 | 1.000 |
| All taxa | all nectaries pooled | 0.543 | 0.457 | 45 | 0.084 | 0.168 |
| Bee-associated genera removed | *E. milii* | 0.674 | 0.559 | 49 | 0.027 | 0.082 |
| Bee-associated genera removed | *M. indica* | 0.833 | 0.813 | 37 | 0.375 | 0.563 |
| Bee-associated genera removed | *T. cistoides* | 0.604 | 0.618 | 29 | 0.922 | 0.922 |
| Bee genera removed, ASV_15 included | *E. milii* | 0.680 | 0.573 | 48 | 0.037 | 0.111 |
| Bee genera removed, ASV_15 included | *M. indica* | 0.843 | 0.828 | 34 | 0.557 | 0.835 |
| Bee genera removed, ASV_15 included | *T. cistoides* | 0.625 | 0.634 | 28 | 1.000 | 1.000 |
| Three driver ASVs removed | *E. milii* | 0.557 | 0.469 | 45 | 0.084 | 0.252 |
| Three driver ASVs removed | *M. indica* | 0.802 | 0.802 | 28 | 1.000 | 1.000 |
| Three driver ASVs removed | *T. cistoides* | 0.559 | 0.590 | 24 | 0.770 | 1.000 |

A weaker signal remains after removing all bee-associated genera. Convergence toward *E. milii* is still detectable (0.674 to 0.559, raw p = 0.027) while *M. indica* (p = 0.375) and *T. cistoides* (p = 0.922) show none, but the value does not survive correction across the three host plants (BH-adjusted p = 0.082). Counting ASV_15 as bee-associated, which its BLAST placement requires, weakens the signal further (0.680 to 0.573, raw p = 0.037, BH-adjusted 0.111) (Table 2). Across ASVs, nectary relative abundance correlated with the change in gut abundance most strongly for *E. milii* (Spearman rho = 0.461, p < 0.0001), less for *M. indica* (rho = 0.301, p = 0.0035) and not for *T. cistoides* (rho = 0.122, p = 0.312).

Source tracking ranked the three plants in the same order as the distance analysis but returned a much larger contribution from *E. milii*, so the two approaches agree on direction and disagree on magnitude. On the full community, nectaries accounted for 17.2% of gut composition, with *E. milii* contributing 12.1%, *M. indica* 2.7% and *T. cistoides* 2.5%, and the *E. milii* contribution rising from 6.9% at Time 1 to 17.3% at Time 2 (p = 0.0020) (S3 Fig). Repeating the analysis after removing every bee-associated genus, the estimated *E. milii* contribution rose from 9.6% to 31.0%, increasing in all ten colonies (p = 0.00195), while *M. indica* (p = 0.492) and *T. cistoides* (p = 0.131) did not change and the unassigned fraction fell from 73.4% to 62.0%. This estimate carries three caveats: every library was rarefied to 2,957 reads, the depth of the shallowest source, discarding most of the gut data; the estimates are model outputs without associated uncertainty, so a paired test on them treats fitted values as measurements; and the deepest nectary source, Mind-P02, was assigned a contribution of essentially zero. In the reverse direction, Time 1 gut communities accounted for 51.3% of nectary composition.

Seven ASVs were present in a floral nectary and in Time 2 guts but absent from Time 1 guts, none in more than one plant species. A bacterium arriving from flowers between the two samplings would produce that distribution, so the seven ASVs are termed delayed colonizers here; none exceeded 0.012% of reads in any gut library.

### Nectary libraries carry a large bee-associated fraction that is not an indexing artifact

Genera characteristic of corbiculate bee guts made up 77.3% of the *E. milii* nectary communities, 69.0% of *T. cistoides* and 31.9% of *M. indica*, against 75.1% and 84.0% in guts at the two time points (S2 Fig B); counting ASV_15 as bee-associated raises these to 79.1%, 73.9%, 34.1%, 78.0% and 84.9%. *Snodgrassella*, a specialized bee-associated gut symbiont not regarded as a typical resident of floral nectar, accounted for 27.5-30.2% of the *E. milii* libraries and 46.7-47.2% of the *T. cistoides* libraries. Consistent with this, the *E. milii* nectary community was dominated by *Zymobacter* (29.85%) and *Snodgrassella* (28.88%), and *T. cistoides* by *Snodgrassella* (46.98%); only *M. indica* was dominated by a non-bee taxon, *Acinetobacter* (53.90%) (Fig 2B).

Two explanations for that bee signal can be separated with these data, and they lead to opposite conclusions. Either foraging bees deposited these bacteria on the flowers they visited, in which case the finding is biological, or reads from the gut libraries were assigned to the nectary libraries in error during sequencing, in which case the finding is a laboratory artifact. Because the libraries were indexed combinatorially, a misassigned read carries a valid index pair and is not discarded, so misassignment was tested against three predictions that lane-wide index hopping would make about these libraries. None of the three predictions holds.

First, plant organellar reads are not spread across the gut libraries in the way a lane-wide artifact would spread them. Two of the twenty gut libraries contain no plant chloroplast or mitochondrial reads at all and four contain fewer than fifteen, while the remaining fourteen carry 194 to 6,865. Misassignment acts on every library in a lane at a similar rate and cannot produce zeros, whereas variable amounts of plant material in the crop can.

Second, the rate of misassignment required is implausible. The 1,360,882 reads of *Snodgrassella* ASV_1 distributed uniformly at a hopping rate of 1% would place approximately 523 reads in each nectary library; the observed median is 6,040. Explaining the observed abundance would require a rate near 11%, five times the upper end of the 0.1-2% reported for patterned flow cells.

Third, the nectary library least exposed to misassignment is not the least affected. Tcis-P02 carries an i5 sequence used by no other library in the run and shares an index with only two gut libraries, against eight for every other nectary sample. If misassignment were the source it should show the weakest bee signal; it contains Snodgrassella at 46.7% of bacterial reads, the second highest of the six. All three predictions of lane-wide index hopping therefore fail, and misassignment does not account for the bee-associated fraction of the nectary libraries.

## Discussion

### The temporal change is a shift in dominance, not in membership

Three results together define what happened between the two samplings. Observed richness and phylogenetic diversity were unchanged, all evenness-weighted indices increased, and the nine-ASV core was retained in full with no losses. The community did not gain or lose taxa on balance; it redistributed abundance among the taxa it already had. The same conclusion has recently been reached for a different meliponine on a spatial rather than a temporal axis: gut communities of *Tetragonula laeviceps* differ across a biogeographic barrier mainly through shifts in the relative abundance of shared lineages rather than replacement of dominant taxa [57]. Core stability under environmental perturbation has likewise been reported in *T. carbonaria* [18]. Turnover among the 520 sparse gut ASVs changed which of them were detected, not how many or what share of the reads they carried. The ASVs lost carried a median of 6 reads and the ASVs gained a median of 8.5, both at the detection limit of these libraries. An ASV present at so few reads can be missed in one library and detected in the next by chance alone, so these data do not separate sampling variation from bacteria arriving in and leaving the gut. The sparse-ASV turnover and the redistribution of abundance among the dominant taxa therefore rest on different evidence, and combining both into one turnover value would report two results as one.

The shift among the abundant taxa was a single exchange: one *Zymobacter* population expanded roughly eightfold across all ten colonies while *Snodgrassella* decreased by about one third. Four differential abundance frameworks varied in how many ASVs reached significance, which is expected when a dominant taxon shifts in compositional data, but all agreed on direction. The exchange is a colony-wide change in community structure rather than a statistical artifact.

The unit of observation is the colony. Ten guts were pooled per colony and date, so each library estimates the colony’s forager-associated community rather than any individual bee, and sampling was restricted to active foragers at both dates, which holds task group constant. Pooling also leaves the evenness result open to two readings. A rise in Pielou J’ from 0.334 to 0.443 in a pool of ten guts follows either from each bee carrying a more even community or from bees differing more from one another, some retaining *Snodgrassella* dominance and others dominated by *Zymobacter*. Sequencing individual guts would separate the two. Worker task accounts for much of the variation in bacterial load and composition in *A mellifera* [58] and remains uncharacterized in Meliponini.. Because the workers present at Time 2 were largely not those present at Time 1, the comparison is between forager cohorts of the same colony. Cohort sampling variation would act independently in each colony, whereas the *Zymobacter* increase appeared in all ten. What the design does not separate is whether the community within established foragers shifted or the colony recruited foragers carrying a different community; both readings require following marked individuals or measuring colony demography.

Hall et al. [16] followed stingless bee foragers after colony relocation and observed *Snodgrassella* disappearing while *Zymobacter* appeared as a relatively abundant taxon over a comparable interval. The same directional exchange appears here in a different bee genus, on a different continent, and without experimental manipulation, so the decline of *Snodgrassella* alongside the expansion of *Zymobacter* may be a reproducible response to environmental change rather than to relocation specifically.

Sugar supply is one driver that would produce the exchange without any interaction between the two taxa. *Zymobacter* is an osmotolerant, facultatively anaerobic fermenter recovered from honey [59] and from the gut of the social wasp *Vespula pensylvanica* [60], whereas *S. alvi* is an oxidizer of carboxylic acids rather than a sugar fermenter [61], so a rise in nectar intake would supply the one and not the other. Two resident sugar users did not follow. The Orbaceae variant, whose closest relatives are saccharolytic fermenters [61], did not rise (2.93% to 0.89%, down in 6 of 10 colonies, p = 0.11), and *Bombella*, an osmophilic bacterium of nectar and larval food, held at 2.16% and 2.10%. Sucrose supplementation restructures the gut community of *Melipona quadrifasciata*, shifting it toward acetic acid bacteria and unclassified lactobacilli [62], and the lactobacilli half of that response appears here: an unassigned Lactobacillaceae carries the largest single fold change in the present dataset (+2.76), with *Fructobacillus* and *Vagococcus* rising alongside. Elevated sugar therefore accounts for the direction of the largest changes and not for the behavior of every saccharolytic resident, and the interval carried no manipulation, so the driver is not established by these data. A bee gut community in which *Zymobacter* reaches 29% relative abundance nonetheless appears to be undescribed.

The identity of these ASVs requires attention. The dominant variant is 98.4% identical to the *Z. palmae* type strains, below the identity conventionally used to delimit species. The next-nearest named genus, *H. alkalilenta*, matches the same variant at 97.6%, a gap of 0.8 percentage points, or two nucleotides across the 253-nt fragment (Table 1). *Halomonadaceae* associated with bees are currently being described: *Carnimonas bestiolae* and *Cernens ardua* were recently isolated from the solitary bee *Megachile sculpturalis*, with *Carnimonas* and *Halotalea* as their nearest neighbors, and amplicon ASVs matching *C. bestiolae* were recovered from three insect gut datasets on reanalysis [63]. The ASVs reported here therefore sit within a bee-associated radiation of *Halomonadaceae* whose taxonomy is unsettled, and we refer to them as *Zymobacter* sp.

The four dominant *Zymobacter* variants occupy separate genomes whose rank is unresolved. Sequence similarity alone would place the four variants within the range of intragenomic 16S operon copies of a single strain [35,64], but the distribution of the four across libraries excludes an operon origin. One or two differences over 253 nucleotides are compatible with strains of one species and with several species, and the V4 region distinguishes neither.

Three of the most abundant variants in this community cannot be placed in a named genus from the V4 region, and two separate obstacles produce that outcome. T The marker is the smaller one: 253 nucleotides do not separate lineages that differ at one or two positions, so the four *Zymobacter* variants cannot be placed at strain or species rank from sequence alone. The reference set is the larger. *Snodgrassella* ASV_1 sits 2.8 percentage points from the nearest named *Snodgrassella* genome, the Orbaceae variant 3.9 points from *Gilliamella apicola*, and *Zymobacter* ASV_2 1.6 points from the *Zymobacter palmae* type strains, and for all three the closest database entry is an uncultured clone from one survey of corbiculate bees [56] rather than a characterized organism. A longer marker does not close a gap of that kind, because what is missing is the reference and not the sequence. Long-read sequencing of isolates and of whole communities would recover complete ribosomal operons alongside the rest of the genome, and isolates would supply the type material that formal description requires under the International Code of Nomenclature of Prokaryotes, with the SeqCode now admitting genome sequences as nomenclatural types where culture fails [65]. Until such references exist, amplicon surveys of Neotropical stingless bees will continue to recover abundant bacteria that can be counted but not named.

### Colony identity did not structure these communities

The temporal shift was shared by all ten colonies. *Zymobacter* rose in every colony and *Snodgrassella* fell in eight, and dispersion among colonies did not increase over the interval (p = 0.916), so the ten communities moved together rather than apart. Colony-intrinsic drivers such as brood dynamics, queen age or colony strength act on one hive at a time and would carry each colony along its own trajectory. Parallel movement in ten hives points instead to a driver acting on all of them at once, and the shared environment is where such a driver has to sit.

No colony-specific signature was detectable, which fits the same reading. Colony identity explained no significant variation in Bray-Curtis composition, within-colony distances across time were no smaller than between-colony distances, and a colony’s own later sample was its nearest neighbor in one case out of ten. The unweighted UniFrac colony term (at F= 1.22) accounts for little more per degree of freedom than the residual does. Colonies standing side by side in one meliponary therefore behave as replicates of a common environment rather than as individuals with distinct microbiota.

The power to detect a colony signature is bounded by the design: with ten colonies sampled twice, the colony term consumes nine of nineteen degrees of freedom, so a weak signature would escape detection. That bound applies to the colony term and not to the shared shift, which rests on ten colonies moving in the same direction. The same collapse of between-colony differences under a common environmental change has been reported for *Tetragonula carbonaria* after relocation [16]. All ten colonies stood in one meliponary and foraged on the same resources, so the shared shift reported here is a property of that site in that month.

### The convergence on *E. milii* is real but does not mean colonization

Gut communities became more similar to the *E. milii* nectary community, while distances to the other two plant species did not change. Because the nectaries were sampled only at Time 1, the movement is on the gut side. The intuitive interpretation, that bees acquired these bacteria from *E. milii* flowers during the intervening month.

ASVs gained or lost from the gut were not enriched for nectary-associated taxa under any host plant or threshold, and were significantly depleted in all eighteen tests, meaning the shared gut-nectary ASVs are those that persist. The abundance profile of the shared ASVs explains the depletion: the 100 shared ASVs are 17.9% of gut richness but 96.6% of gut reads, the dominant and persistent fraction. The 88% turnover recorded by the Sørensen partition therefore occurs almost entirely among sparse, gut-only ASVs near the detection limit, and is decoupled from the convergence. Flower-associated read fractions also rose by a similar amount for all three plants rather than preferentially for *E. milii*.

Decomposition identifies the mechanism. Three ASVs account for three quarters of the distance change, and all three are resident gut ASVs whose abundances moved toward proportions already present in the *E. milii* nectary. Removing those three abolishes the convergence. The change in distance is an arithmetic consequence of the internal *Snodgrassella*-*Zymobacter* exchange, not evidence of transmission. Reporting distance metrics without this taxon-level decomposition would have supported a conclusion the data do not justify.

The sampled tissue was the whole digestive tract, crop included. The communities described therefore combine resident symbionts with recently ingested material, which is the appropriate compartment for testing floral acquisition and a broader one than the hindgut communities usually reported for corbiculate bees.

Nectaries were sampled at Time 1 only, with two replicate pools per plant species. The test for floral acquisition therefore runs against a fixed reference rather than a contemporaneous one, and two pools per species limits how broadly each profile can be generalized to the plant species as a whole rather than the two individuals sampled. The three species were selected by their dominance in the colonies’ pollen stores, which establishes that the foragers visited them but not how much nectar each supplied, so the nectary communities sampled represent the floral surfaces the colonies contacted most often rather than their principal nectar sources.

Whether any host-specific signal survives is genuinely unresolved, and the two analyses that address it disagree. After removing all bee-associated genera, the Bray-Curtis convergence toward *E. milii* remains detectable nominally but does not survive correction across the three host plants, and it weakens further once the *Gilliamella* variant is correctly counted as bee-associated. Source tracking on the same reduced dataset points the same way with a larger effect, estimating that the *E. milii* contribution triples and doing so in all ten colonies. The disagreement is interpretable: Bray-Curtis asks whether the whole residual profile moved closer, while source tracking asks what fraction of it can be attributed to each source, so a shift concentrated in few taxa moves the second far more than the first. Neither settles the question here, and the source-tracking estimate rests on libraries rarefied to 2,957 reads, which discards 88% of the non-bee gut reads while retaining a mean of 61 of the 50 to 133 non-bee ASVs per library. We therefore report a consistent ordering among host plants, with *E. milii* ranked first by every method used, and do not treat a host-specific effect as established. High foraging activity offers a plausible explanation for the ordering, since *E. milii* was among the most abundant pollen types in the hives and flowers continuously as a drought-tolerant ornamental, and the pollen stores of *T. angustula* in mixed meliponaries are typically dominated by a few plant species [28], but a single floral sampling cannot establish transmission.

Flowers are shared surfaces where bees both acquire and deposit bacteria [23–25,66], and how much of a gut community they supply is unsettled. Recent work nonetheless shows that crop and gut communities can remain decoupled from nectar and mouthpart profiles [26], with bacteria and fungi following distinct dispersal routes among bees, honey and flowers [67]. Our data argue against direct flower-to-gut colonization as the driver of the temporal convergence in this system, while confirming that the dominant, abundant fraction is shared between both environments. Candidate colonizers were therefore sought in a community that already contained recently ingested nectar, and the seven found stayed below a tenth of a percent of gut reads in every library.

### The nectary libraries are not independent environmental samples

Bee-associated taxa comprised 79% of reads in *E. milii* nectaries and 74% in *T. cistoides* once ASV_15 is counted, and 77% and 69% without it. Those aggregates depend on which taxa the list contains, and *Zymobacter* carries 29.9 of the 77.3 percentage points in *E. milii* against 10.6 of 69.0 in *T. cistoides*, so the strongest single line of evidence is *Snodgrassella* alone, which reaches 47% of bacterial reads in *T. cistoides* and 29% in *E. milii*. Because *Snodgrassella* is a highly specialized bee-associated gut bacterium and is not regarded as a typical resident of floral nectar, its presence in floral nectaries is consistent with deposition by flower-visiting bees [68,69]. Laboratory misassignment via lane-wide index hopping fails to explain these results, as all three of its core predictions are contradicted by the data. First, a widespread hopping artifact cannot account for the total absence of plant organellar reads in two gut libraries. Second, the observed *Snodgrassella* abundance would demand an 11% hopping rate—far exceeding the typical 0.1–2% baseline reported for patterned flow cells. Finally, the nectary library least vulnerable to misassignment yielded the second-highest bee signal among all six samples. Genuine biological origin is therefore the most parsimonious explanation.

The bee signal in the nectaries affects the floral data alone, including the source-tracking estimate that attributes 51.3% of nectary composition to Time 1 gut communities and the baseline composition of the nectaries themselves. The gut community findings are unaffected, because those rest on paired, within-colony comparisons over time. Floral nectary libraries collected from open, visited flowers cannot be treated as independent environmental references for bee gut communities, because bee-associated taxa made up a majority of the bacterial reads in two of the three plant species sampled here.

No-template controls were amplified with every PCR batch and gave no detectable product, so none was sequenced, and extraction blanks were not included. Reagent DNA introduced during extraction therefore cannot be quantified, and the nectary libraries are where that matters, at 18.4% bacterial reads on average. The principal nectary result does not depend on that quantification: *Snodgrassella* is an obligate bee gut symbiont and does not appear among the genera reported as reagent contaminants [70], so its presence at 29–47% of nectary reads cannot be explained by kit or reagent DNA. Gut libraries, at 99.1% bacterial reads and a minimum of 121,821 reads per library, are not in the biomass range where reagent contamination is material.

### *T. angustula* retains both ancestral corbiculate symbionts, in divergent form

*Snodgrassella* dominates the gut community at 46% mean relative abundance, and three further corbiculate-associated genera hold core membership: *Bombilactobacillus*, *Limosilactobacillus* and *Bombella*. The core also contains a single Orbaceae variant present in all twenty gut libraries and carrying 2.9% of reads at Time 1. SILVA left that variant unassigned at genus level, but it matches *Gilliamella* sp. AnaM5 at 98.4% identity across the 253-nt V4 fragment and *G. apicola* at 96.1%, and every named match among its closest database relatives is a *Gilliamella*.

Neither symbiont is close to its *Apis mellifera* counterpart. Across the same fragment, the *Snodgrassella* variant differs from *S. alvi* reference sequences of *A. mellifera* origin at seven positions (97.2% identity) and the *Gilliamella* variant from *G. apicola* at ten. Both fall below the 98.7% identity conventionally used to delimit species in near-full-length 16S, a threshold that a fragment of this length can only approximate. A naive Bayesian classifier withdraws the *Snodgrassella* genus call at a stricter bootstrap threshold and returns no genus for the *Gilliamella* variant at either threshold. Divergence of this depth has been documented directly in the gut symbionts of Neotropical stingless bees [13,14].

Retention of the corbiculate core was partial: *Frischella*, *Bartonella*, *Apibacter* and *Commensalibacter* were not detected, and the single ASV assigned to *Bifidobacterium* carried nine reads in one gut library. *T. angustula* therefore belongs with the meliponines that keep the classical phylotypes in divergent form, and not with the *Melipona* species that have lost *Snodgrassella* and *Gilliamella* together [10,11]. Kueneman et al. [9] report both that the social bee core is fragmented across host species and that the socially associated taxa of Neotropical bees carry unexpectedly high sequence variation, and symbiont gain, loss and replacement are frequent even among *Apis* species [15], so the Meliponini are better described as a clade of divergent gut communities than as carriers of one conserved microbiome. These data constitute the first gut microbiome baseline for a Colombian stingless bee population and add to the small number of Neotropical meliponine surveys available [71].

### Environmental context

Rainfall is entirely confounded with time in this design, so what follows is a candidate explanation and not a tested one. The one-month interval bracketed a discrete meteorological event: 50.4 mm over three days, the first rainfall above 10 mm in 286 days, beginning five days after the first sampling and ending 24 days before the second, after nine months that had delivered 41.0 mm in total. Field observations are consistent with that constraint, since initial sampling was postponed for lack of blooming vegetation, after which the two time points were collected exactly one month apart. In seasonally dry tropical ecosystems reproductive phenology is closely tied to seasonal rainfall and water availability, so a marked shift in precipitation may alter the floral resources available to foragers [72,73]. Neither flowering nor nectar availability was surveyed here, so the link between the rainfall and the eightfold expansion of an osmotolerant, sugar-fermenting bacterium remains untested. Precipitation has been identified as the environmental variable most strongly associated with *A. mellifera* gut community composition under a subtropical climate [74].

### Future directions

Standard 16S rRNA reference databases remain heavily biased toward human, livestock and clinical isolates, leaving wild insect symbionts underrepresented and prone to database-driven misclassification [75,76]. The three divergent ASVs reported here illustrate the consequence: two lose their genus assignment at a stricter classifier threshold and the *Gilliamella* variant receives none at either, in each case for want of close named relatives rather than for want of signal. Genus is therefore the finest rank these data support, and a longer marker would not change that, because the limit is the reference set and not the read.

Closing that gap requires genomes from the organisms themselves. Long-read shotgun metagenomics would recover complete ribosomal operons alongside the rest of the genome, and metagenome-assembled genomes from unstudied stingless bee species would resolve strain-level architecture, characterize metabolic pathways and add references from an unsampled environment [77,78]. Such genomes can now carry formal names without culture, because the SeqCode admits genome sequences as nomenclatural types [65]. For this system, whether the *Zymobacter* ASVs are one strain or several, and whether the divergent *Snodgrassella* and *Gilliamella* lineages are undescribed species, will be settled by genome sequencing or isolation rather than by deeper amplicon coverage.

Amplicon data measure proportions. Bacterial load was not quantified, so a decline in *Snodgrassella* and a constant *Snodgrassella* population diluted by the expansion of *Zymobacter* produce the same proportions. Separating the two requires qPCR or a spike-in standard alongside the amplicon survey, and would establish whether the core persists in absolute as well as relative terms.

## Conclusions

The gut bacterial community of *T. angustula* changed measurably within one month, but not in the way an environmental-acquisition model predicts. Richness and phylogenetic diversity were unchanged and the nine-variant core was retained in full. What moved was the balance between a resident symbiont, *Snodgrassella*, and fermentative *Zymobacter* lineages that expanded roughly eightfold in every colony sampled.

Gut communities did converge on the nectary profile of *E. milii*, but three ASVs account for three quarters of that change, and removing them abolishes it. ASVs shared between gut and nectary were significantly conserved against turnover rather than newly acquired, in all eighteen tests. The convergence is an arithmetic consequence of redistribution among resident taxa, not evidence of colonization from flowers.

*T. angustula* retains both ancestral corbiculate symbionts, *Snodgrassella* and *Gilliamella*, each as a divergent lineage at 97.2% and 96.1% identity to it’s *A. mellifera* counterpart. This places the species among the meliponines that conserve the classical phylotypes in deeply divergent form rather than among those that have lost them. These are the first gut microbiota data for a Colombian stingless bee.

Resolving whether the *Zymobacter* expansion tracks nectar availability will require sampling across a full annual cycle, with paired nectary collections, a flowering phenology survey and sequenced controls.

## Author contributions

Conceptualization: PASC. Data curation: CEM. Formal analysis: CEM, BEPH. Funding acquisition: PASC. Investigation: PASC. Methodology: PASC, BEPH, CEM. Project administration: PASC. Resources: PASC, BEPH, CEM. Software: CEM. Supervision: PASC. Validation: CEM, BEPH. Visualization: CEM, BEPH. Writing - original draft: CEM, BEPH. Writing - review and editing: CEM, BEPH, PASC.

CEM, Maldonado, Carlos E.; BEPH, Padilla Hurtado, Beatriz E.; PASC, Sepúlveda-Cano, Paula Andrea.

## Data availability

The 16S rRNA gene sequence data generated in this study have been deposited in the NCBI Sequence Read Archive under BioProject accession PRJNA1483805 (SRA study SRP713745). The 26 libraries are available under BioSample accessions between SAMN61189819 and SAMN61191326, which are not contiguous, and SRA run accessions SRR39384876-SRR39384895 (bee gut) and SRR39402158-SRR39402163 (floral nectary). A complete listing of sample identifiers with their corresponding BioSample, experiment and run accessions is provided in S2 Table.

Raw meteorological observations are publicly available from the Colombian open data portal (https://www.datos.gov.co) for station code 0015015120; the daily series aggregated from them and used here is provided as S2 Dataset. All other data underlying the findings are contained within the manuscript and its Supporting Information files.

## Acknowledgments

We thank Julitza Fuentes for sample collection and for dissecting the digestive tracts of *T. angustula*, and Edwin Ordoñez for the palynological analysis of the colonies’ pollen stores. We thank Biommit for coordinating the sequencing service and for the preliminary analysis of the sequence data.

## Supporting information

**S1 Fig. Library composition by read class.** Bacterial, chloroplast, mitochondrial and other non-bacterial fractions of non-chimeric reads in each of the 26 libraries. (A) Bee gut libraries, labeled by colony of origin and grouped by time point. (B) Floral nectary libraries, grouped by plant species.

**S2 Fig. Decomposition of the gut-to-nectary convergence.** (A) The eight largest of 624 per-ASV contributions to the change, from Time 1 to Time 2, in mean Bray-Curtis distance between bee gut communities and *Euphorbia milii* nectaries, multiplied by 100. Each ASV contributes half the absolute difference between its relative abundance in the gut and in the nectary. Bars are colored by genus: *Snodgrassella* blue, *Zymobacter* orange, all others grey. The summed change across the 624 ASVs, computed on mean profiles, is −0.2623; the three largest contributors account for 75% of it and the eight shown for 96%. (B) Genera characteristic of corbiculate bee guts as a percentage of reads, for the gut libraries at each time point and the nectary libraries of each plant species. Points are individual libraries; horizontal bars are group means.

**S3 Fig. Microbial source tracking.** FEAST-estimated contribution of each plant species’ nectary community to each bee gut library, with the unassigned fraction in grey. Libraries are labeled by colony and grouped by time point. Every library was rarefied to the depth of the smallest library in the analysis.

**S4 Fig. Rarefaction curves.** Observed amplicon sequence variants as a function of sequencing depth, computed on bacterial reads after removal of chloroplast, mitochondrial and phylum-unassigned ASVs. (A) The twenty bee gut libraries, colored by time point; the dashed line marks the smallest gut library at 121,821 reads. (B) The six floral nectary libraries, colored by plant species. Curves approach their asymptote below the depth sequenced in every library except Tcis-P02, which yielded 261 bacterial reads.

**S1 Table. Per-library read tracking.** Read counts at each processing stage, and the bacterial percentage, for all 26 libraries.

**S2 Table. Sample identifiers and sequence accession numbers.** Sample type, host or plant species, colony or plant, collection date, BioSample accession and SRA run for each of the 26 libraries.

**S3 Table. Nectary library sensitivity analysis.** Alpha diversity and the by-host tests recomputed with all six nectary libraries, with Tcis-P02 excluded, and with both *Tribulus cistoides* libraries excluded.

**S4 Table. Amplicon sequence variant table: read counts, taxonomic assignment and representative sequences.** Read counts for all 691 ASVs across the 26 libraries, with the SILVA nr99 v138.2 assignment at a bootstrap threshold of 50 and the representative sequence of each variant.

**S5 Table. Alpha diversity indices per library.** Observed ASVs, Shannon, Simpson, inverse Simpson, Pielou J’ and Faith’s phylogenetic diversity for each of the 26 libraries.

**S1 Text. Supplementary methods and results.** The bee-associated genus list, the permutation scheme, the reasons for the model choices and for the tests not performed, the sequential and UniFrac PERMANOVA models, and the differential abundance results under four frameworks.

**S1 Dataset. Phylogeny of the amplicon sequence variants.** Neighbor-joining tree of the 624 bacterial ASVs in Newick format, inferred from maximum-likelihood distances on a DECIPHER alignment and midpoint-rooted. Faith’s phylogenetic diversity and both UniFrac distances were computed on this tree.

**S2 Dataset. Daily weather record.** Daily precipitation, mean relative humidity, and mean, minimum and maximum temperature at automatic weather station Universidad Tecnológica - AUT (IDEAM code 0015015120) from 1 January 2018 to 31 December 2019, in comma-separated format.

## References

1. Koch H, Abrol DP, Li J, Schmid-Hempel P. Diversity and evolutionary patterns of bacterial gut associates of corbiculate bees. Mol Ecol. 2013;22(7):2028–44. doi:10.1111/mec.12209

2. Kwong WK, Moran NA. Gut microbial communities of social bees. Nat Rev Microbiol. 2016;14(6):374–84. doi:10.1038/nrmicro.2016.43

3. Mazel F, Prasad A, Engel P. Host specificity of gut microbiota associated with social bees: patterns and processes. Microbiol Mol Biol Rev. 2025;89(2):e0008023. doi:10.1128/mmbr.00080-23

4. Bonilla-Rosso G, Engel P. Functional roles and metabolic niches in the honey bee gut microbiota. Curr Opin Microbiol. 2018;43:69–76. doi:10.1016/j.mib.2017.12.009

5. Powell JE, Martinson VG, Urban-Mead K, Moran NA. Routes of acquisition of the gut microbiota of the honey bee *Apis mellifera*. Appl Environ Microbiol. 2014;80(23):7378–87. doi:10.1128/AEM.01861-14

6. Engel P, Martinson VG, Moran NA. Functional diversity within the simple gut microbiota of the honey bee. Proc Natl Acad Sci U S A. 2012;109(27):11002–7. doi:10.1073/pnas.1202970109

7. Kešnerová L, Mars RAT, Ellegaard KM, Troilo M, Sauer U, Engel P. Disentangling metabolic functions of bacteria in the honey bee gut. PLoS Biol. 2017;15(12):e2003467. doi:10.1371/journal.pbio.2003467

8. Raymann K, Moran NA. The role of the gut microbiome in health and disease of adult honey bee workers. Curr Opin Insect Sci. 2018;26:97–104. doi:10.1016/j.cois.2018.02.012

9. Kueneman JG, Bonadies E, Thomas D, Roubik DW, Wcislo WT. Neotropical bee microbiomes point to a fragmented social core and strong species-level effects. Microbiome. 2023;11(1):150. doi:10.1186/s40168-023-01593-z

10. Cerqueira AES, Hammer TJ, Moran NA, Santana WC, Kasuya MCM, da Silva CC. Extinction of anciently associated gut bacterial symbionts in a clade of stingless bees. ISME J. 2021;15(9):2813–6. doi:10.1038/s41396-021-01000-1

11. Tola YH, Waweru JW, Ndungu NN, Nkoba K, Slippers B, Paredes JC. Loss and gain of gut bacterial phylotype symbionts in Afrotropical stingless bee species (Apidae: Meliponinae). Microorganisms. 2021;9(12):2420. doi:10.3390/microorganisms9122420

12. Cerqueira AES, Lima HS, Silva LCF, Veloso TGR, de Paula SO, Santana WC, et al. *Melipona* stingless bees and honey microbiota reveal the diversity, composition, and modes of symbionts transmission. FEMS Microbiol Ecol. 2024;100(7):fiae063. doi:10.1093/femsec/fiae063

13. Sarton-Lohéac G, Nunes da Silva CG, Mazel F, Baud G, de Bakker V, Das S, et al. Deep divergence and genomic diversification of gut symbionts of Neotropical stingless bees. mBio. 2023;14(2):e0353822. doi:10.1128/mbio.03538-22

14. Haag KL, Stein LQ, Nunes da Silva CG, Mazel F, Prasad A, Engel P. Conserved gut microbiomes with cross-species spillover between sympatric Neotropical stingless bees and honey bees. Appl Environ Microbiol. 2026;92(5):e0248325. doi:10.1128/aem.02483-25

15. Prasad A, Pallujam AD, Siddaganga R, Suryanarayanan A, Mazel F, Brockmann A, et al. Evolution of gut microbiota across honeybee species revealed by comparative metagenomics. Nat Commun. 2025;16(1):9069. doi:10.1038/s41467-025-64115-5

16. Hall MA, Brettell LE, Liu H, Nacko S, Spooner-Hart R, Riegler M, et al. Temporal changes in the microbiome of stingless bee foragers following colony relocation. FEMS Microbiol Ecol. 2020;97(1):fiaa236. doi:10.1093/femsec/fiaa236

17. Haag KL, Caesar L, da Silveira Regueira-Neto M, de Sousa DR, Montenegro Marcelino V, de Queiroz Balbino V, et al. Temporal changes in gut microbiota composition and pollen diet associated with colony weakness of a stingless bee. Microb Ecol. 2022;85(4):1514–26. doi:10.1007/s00248-022-02027-3

18. Mills TJT, Nelson TM, Pearson LA, Neilan BA. Hive transplantation has minimal impact on the core gut microbiome of the Australian stingless bee, *Tetragonula carbonaria*. Microb Ecol. 2023;86(3):2086–96. doi:10.1007/s00248-023-02222-w

19. Álvarez-Pérez S, Herrera CM. Composition, richness and nonrandom assembly of culturable bacterial-microfungal communities in floral nectar of Mediterranean plants. FEMS Microbiol Ecol. 2013;83(3):685–99. doi:10.1111/1574-6941.12027

20. Vannette RL, Fukami T. Contrasting effects of yeasts and bacteria on floral nectar traits. Ann Bot. 2018;121(7):1343–9. doi:10.1093/aob/mcy032

21. Álvarez-Pérez S, Lievens B, Fukami T. Yeast-bacterium interactions: the next frontier in nectar research. Trends Plant Sci. 2019;24(5):393–401. doi:10.1016/j.tplants.2019.01.012

22. Nicolson SW. Sweet solutions: nectar chemistry and quality. Philos Trans R Soc Lond B Biol Sci. 2022;377(1853):20210163. doi:10.1098/rstb.2021.0163

23. Keller A, McFrederick QS, Dharampal P, Steffan S, Danforth BN, Leonhardt SD. (More than) hitchhikers through the network: the shared microbiome of bees and flowers. Curr Opin Insect Sci. 2020;44:8–15. doi:10.1016/j.cois.2020.09.007

24. McFrederick QS, Thomas JM, Neff JL, Vuong HQ, Russell KA, Hale AR, et al. Flowers and wild megachilid bees share microbes. Microb Ecol. 2016;73(1):188–200. doi:10.1007/s00248-016-0838-1

25. Argueta-Guzmán M, Spasojevic MJ, McFrederick QS. Solitary bees acquire and deposit bacteria via flowers: testing the environmental transmission hypothesis using Osmia lignaria, Phacelia tanacetifolia, and *Apilactobacillus* micheneri. Ecol Evol. 2025;15(4):e71138. doi:10.1002/ece3.71138

26. Warren ML, Tsuji K, Decker LE, Kishi M, Yang J, Howe AC, et al. Bacteria in honeybee crops are decoupled from those in floral nectar and bee mouths. Microb Ecol. 2025;88(1):46. doi:10.1007/s00248-025-02544-x

27. Urquizo ON, Cardozo-Alarcón F, Adler M, Lozano R, Calcina-Mamani S, Collao-Alvarado K, et al. Pollen preference patterns by *Tetragonisca angustula* (Apidae: Meliponini) in a Boliviano-Tucumano forest. Neotrop Entomol. 2022;51(5):649–59. doi:10.1007/s13744-022-00986-3

28. Simões-Vieira RC, Maia ACD, Carvalho AT. Pollen composition from coexisting *Melipona scutellaris* and *Tetragonisca angustula* nests in a semi-urban meliponary setting. Neotrop Entomol. 2024;54(1):3. doi:10.1007/s13744-024-01214-w

29. Nates-Parra G, Rosso-Londoño JM. Diversidad de abejas sin aguijón (Hymenoptera: Meliponini) utilizadas en meliponicultura en Colombia. Acta Biol Colomb. 2013;18(3):415–26. Spanish. doi:10.15446/abc.v18n3.38543

30. Miorin PL, Levy Junior NC, Custodio AR, Bretz WA, Marcucci MC. Antibacterial activity of honey and propolis from *Apis mellifera* and *Tetragonisca angustula* against *Staphylococcus aureus*. J Appl Microbiol. 2003;95(5):913–20. doi:10.1046/j.1365-2672.2003.02050.x

31. Instituto de Hidrología, Meteorología y Estudios Ambientales (IDEAM). Datos hidrometeorológicos crudos, red de estaciones IDEAM; 2026 [cited 2026 Sep 9]. Database: Portal de Datos Abiertos de Colombia [Internet]. Available from: https://www.datos.gov.co

32. Rubin BER, Sanders JG, Hampton-Marcell J, Owens SM, Gilbert JA, Moreau CS. DNA extraction protocols cause differences in 16S rRNA amplicon sequencing efficiency but not in community profile composition or structure. MicrobiologyOpen. 2014;3(6):910–21. doi:10.1002/mbo3.216

33. Martin M. Cutadapt removes adapter sequences from high-throughput sequencing reads. EMBnet J. 2011;17(1):10–2. doi:10.14806/ej.17.1.200

34. Chen S, Zhou Y, Chen Y, Gu J. fastp: an ultra-fast all-in-one FASTQ preprocessor. Bioinformatics. 2018;34(17):i884–90. doi:10.1093/bioinformatics/bty560

35. Callahan BJ, McMurdie PJ, Rosen MJ, Han AW, Johnson AJA, Holmes SP. DADA2: high-resolution sample inference from Illumina amplicon data. Nat Methods. 2016;13(7):581–3. doi:10.1038/nmeth.3869

36. R Core Team. R: a language and environment for statistical computing [Internet]. Vienna: R Foundation for Statistical Computing; 2026 [cited 2026 Sep 17]. Available from: https://www.R-project.org/

37. Quast C, Pruesse E, Yilmaz P, Gerken J, Schweer T, Yarza P, et al. The SILVA ribosomal RNA gene database project: improved data processing and web-based tools. Nucleic Acids Res. 2013;41(D1):D590–6. doi:10.1093/nar/gks1219

38. McMurdie PJ, Holmes S. phyloseq: an R package for reproducible interactive analysis and graphics of microbiome census data. PLoS One. 2013;8(4):e61217. doi:10.1371/journal.pone.0061217

39. Barnett DJM, Arts ICW, Penders J. microViz: an R package for microbiome data visualization and statistics. J Open Source Softw. 2021;6(63):3201. doi:10.21105/joss.03201

40. Benjamini Y, Hochberg Y. Controlling the false discovery rate: a practical and powerful approach to multiple testing. J R Stat Soc Series B Stat Methodol. 1995;57(1):289–300. doi:10.1111/j.2517-6161.1995.tb02031.x

41. Faith DP. Conservation evaluation and phylogenetic diversity. Biol Conserv. 1992;61(1):1–10. doi:10.1016/0006-3207(92)91201-3

42. Kembel SW, Cowan PD, Helmus MR, Cornwell WK, Morlon H, Ackerly DD, et al. Picante: R tools for integrating phylogenies and ecology. Bioinformatics. 2010;26(11):1463–4. doi:10.1093/bioinformatics/btq166

43. Wright ES. Using DECIPHER v2.0 to analyze big biological sequence data in R. R J. 2016;8(1):352–9. doi:10.32614/RJ-2016-025

44. Schliep KP. phangorn: phylogenetic analysis in R. Bioinformatics. 2011;27(4):592–3. doi:10.1093/bioinformatics/btq706

45. Lozupone C, Knight R. UniFrac: a new phylogenetic method for comparing microbial communities. Appl Environ Microbiol. 2005;71(12):8228–35. doi:10.1128/AEM.71.12.8228-8235.2005

46. Lozupone CA, Hamady M, Kelley ST, Knight R. Quantitative and qualitative beta diversity measures lead to different insights into factors that structure microbial communities. Appl Environ Microbiol. 2007;73(5):1576–85. doi:10.1128/AEM.01996-06

47. Anderson MJ. A new method for non-parametric multivariate analysis of variance. Austral Ecol. 2001;26(1):32–46. doi:10.1111/j.1442-9993.2001.01070.pp.x

48. Oksanen J, Simpson GL, Blanchet FG, Kindt R, Legendre P, Minchin PR, et al. vegan: community ecology package [Internet]. Version 2.7–3; 2026 [cited 2026 Sep 17]. Available from: https://CRAN.R-project.org/package=vegan

49. Anderson MJ. Distance-based tests for homogeneity of multivariate dispersions. Biometrics. 2006;62(1):245–53. doi:10.1111/j.1541-0420.2005.00440.x

50. Baselga A. Partitioning the turnover and nestedness components of beta diversity. Glob Ecol Biogeogr. 2010;19(1):134–43. doi:10.1111/j.1466-8238.2009.00490.x

51. Love MI, Huber W, Anders S. Moderated estimation of fold change and dispersion for RNA-seq data with DESeq2. Genome Biol. 2014;15(12):550. doi:10.1186/s13059-014-0550-8

52. Lin H, Peddada SD. Analysis of compositions of microbiomes with bias correction. Nat Commun. 2020;11(1):3514. doi:10.1038/s41467-020-17041-7

53. Fernandes AD, Macklaim JM, Linn TG, Reid G, Gloor GB. ANOVA-like differential expression (ALDEx) analysis for mixed population RNA-seq. PLoS One. 2013;8(7):e67019. doi:10.1371/journal.pone.0067019

54. De Cáceres M, Legendre P. Associations between species and groups of sites: indices and statistical inference. Ecology. 2009;90(12):3566–74. doi:10.1890/08-1823.1

55. Shenhav L, Thompson M, Joseph TA, Briscoe L, Furman O, Bogumil D, et al. FEAST: fast expectation-maximization for microbial source tracking. Nat Methods. 2019;16(7):627–32. doi:10.1038/s41592-019-0431-x

56. Kwong WK, Medina LA, Koch H, Sing KW, Soh EJY, Ascher JS, et al. Dynamic microbiome evolution in social bees. Sci Adv. 2017;3(3):e1600513. doi:10.1126/sciadv.1600513

57. Pilianto J, Abou El-Ela A, Li J, Du T, Hadi MS, Munawar A, et al. Biogeographic and habitat-associated variation in the gut microbiota of the stingless bee *Tetragonula laeviceps* between Bali and Lombok, two islands situated on opposite sides of the Wallace Line. Insects. 2026;17(7):733. doi:10.3390/insects17070733

58. Kešnerová L, Emery O, Troilo M, Liberti J, Erkosar B, Engel P. Gut microbiota structure differs between honeybees in winter and summer. ISME J. 2020;14(3):801–14. doi:10.1038/s41396-019-0568-8

59. Stavropoulou E, Remmas N, Voidarou CC, Vrioni G, Konstantinidis T, Ntougias S, et al. Microbial community structure among honey samples of different pollen origin. Antibiotics (Basel). 2023;12(1):101. doi:10.3390/antibiotics12010101

60. Rothman JA, Loope KJ, McFrederick QS, Wilson Rankin EE. Microbiome of the wasp *Vespula pensylvanica* in native and invasive populations, and associations with Moku virus. PLoS One. 2021;16(7):e0255463. doi:10.1371/journal.pone.0255463

61. Kwong WK, Engel P, Koch H, Moran NA. Genomics and host specialization of honey bee and bumble bee gut symbionts. Proc Natl Acad Sci U S A. 2014;111(31):11509–14. doi:10.1073/pnas.1405838111

62. Haag KL, Silva AF, Antoniolli HRM, Dornelles LM, Deprá M. Supplementary diets impact the abundance of core bacteria in the gut of a managed stingless bee but not its fat body size. J Appl Entomol. 2025;149(5):737–44. doi:10.1111/jen.13422

63. Botero J, Cnockaert M, Zhang Y, Peeters C, Vandamme P. Carnimonas bestiolae sp. nov. and Cernens ardua gen. nov., sp. nov.: new halotolerant bacteria from the invasive solitary bee Megachile sculpturalis. Syst Appl Microbiol. 2025;48(5):126648. doi:10.1016/j.syapm.2025.126648

64. Sun DL, Jiang X, Wu QL, Zhou NY. Intragenomic heterogeneity of 16S rRNA genes causes overestimation of prokaryotic diversity. Appl Environ Microbiol. 2013;79(19):5962–9. doi:10.1128/AEM.01282-13

65. Hedlund BP, Chuvochina M, Hugenholtz P, Konstantinidis KT, Murray AE, Palmer M, et al. SeqCode: a nomenclatural code for prokaryotes described from sequence data. Nat Microbiol. 2022;7(10):1702–8. doi:10.1038/s41564-022-01214-9

66. Mukhtar S, Hassani MA, Zarrillo T, Cui Z, Sundin GW, Zeng Q. The role of foraging pollinators in assembling the flower microbiota and transmitting the fire blight pathogen Erwinia amylovora. Environ Microbiol. 2024;26(10):e16702. doi:10.1111/1462-2920.16702

67. Tiusanen M, Becker-Scarpitta A, Wirta H. Distinct communities and differing dispersal routes in bacteria and fungi of honey bees, honey, and flowers. Microb Ecol. 2024;87(1):100. doi:10.1007/s00248-024-02413-z

68. Morris MM, Frixione NJ, Burkert AC, Dinsdale EA, Vannette RL. Microbial abundance, composition, and function in nectar are shaped by flower visitor identity. FEMS Microbiol Ecol. 2020;96(3):fiaa003. doi:10.1093/femsec/fiaa003

69. Hietaranta E, Juottonen H, Kytöviita MM. Honeybees affect floral microbiome composition in a central food source for wild pollinators in boreal ecosystems. Oecologia. 2022;201(1):59–72. doi:10.1007/s00442-022-05285-7

70. Salter SJ, Cox MJ, Turek EM, Calus ST, Cookson WO, Moffatt MF, et al. Reagent and laboratory contamination can critically impact sequence-based microbiome analyses. BMC Biol. 2014;12:87. doi:10.1186/s12915-014-0087-z

71. Ramírez-Ahuja ML, Peña-Carrillo KI, Gómez-Govea MA, Jiménez-Martínez ML, Trujillo-Rodríguez GJ, Espinoza-Ruiz M, et al. Gut microbiota diversity in 16 stingless bee species (Hymenoptera: Apidae: Meliponini). Microorganisms. 2025;13(7):1645. doi:10.3390/microorganisms13071645

72. Borchert R. Soil and stem water storage determine phenology and distribution of tropical dry forest trees. Ecology. 1994;75(5):1437–49. doi:10.2307/1937467

73. Berdugo ML, Rangel-Ch JO. Composición florística del bosque tropical seco del santuario “Los Besotes” y fenología de especies arbóreas dominantes (Valledupar, Cesar, Colombia). Colomb For. 2015;18(1):87–103. Spanish. doi:10.14483/udistrital.jour.colomb.for.2015.1.a06

74. Castelli L, Branchiccela B, Romero H, Zunino P, Antúnez K. Seasonal dynamics of the honey bee gut microbiota in colonies under subtropical climate. Microb Ecol. 2021;83(2):492–500. doi:10.1007/s00248-021-01756-1

75. Prodan A, Tremaroli V, Brolin H, Zwinderman AH, Nieuwdorp M, Levin E. Comparing bioinformatic pipelines for microbial 16S rRNA amplicon sequencing. PLoS One. 2020;15(1):e0227434. doi:10.1371/journal.pone.0227434

76. Abellán-Schneyder I, Matchado MS, Reitmeier S, Sommer A, Sewald Z, Baumbach J, et al. Primer, pipelines, parameters: issues in 16S rRNA gene sequencing. mSphere. 2021;6(1):e01202–20. doi:10.1128/mSphere.01202-20

77. Urban L, Holzer A, Baronas JJ, Hall MB, Braeuninger-Weimer P, Scherm MJ, et al. Freshwater monitoring by nanopore sequencing. Elife. 2021;10:e61504. doi:10.7554/eLife.61504

78. Curry KD, Wang Q, Nute MG, Tyshaieva A, Reeves E, Soriano S, et al. Epsilon-net clustering enables accurate profiling of shotgun metagenomic data at the strain level. BMC Genomics. 2021;22(1):20. doi:10.1186/s12864-020-07310-w

