## Supplementary figures and images for "Short-term dynamics of the gut bacterial community of the stingless bee *Tetragonisca angustula*: dominance shifts among resident taxa"

### Supplemental Figure 1

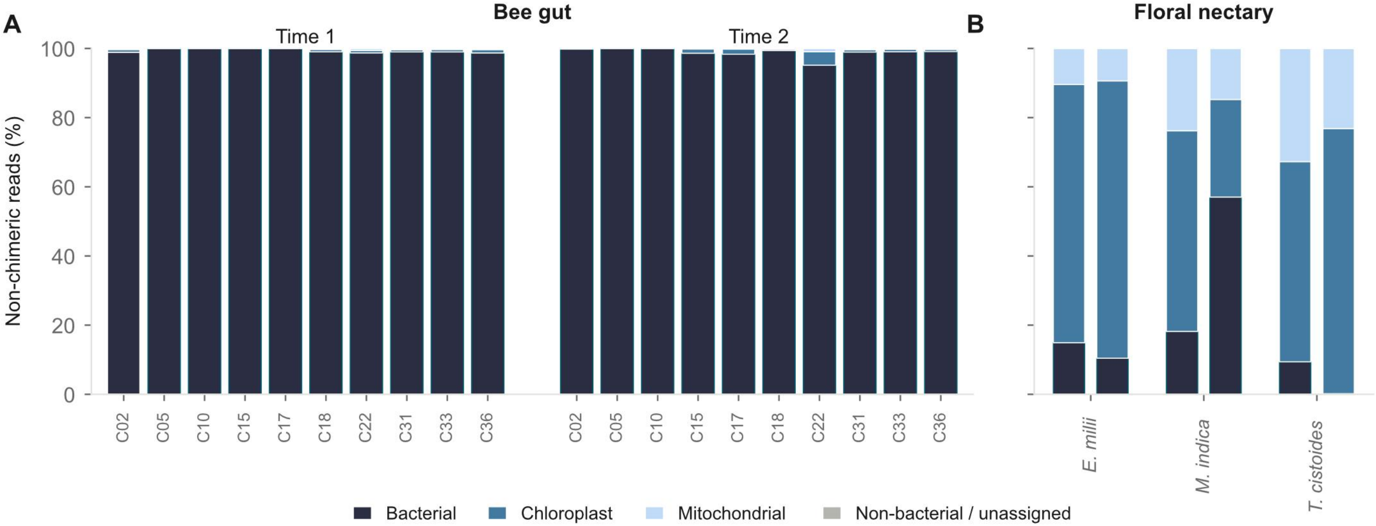

A
Bee gut
Time 1
Time 2
Non-chimeric reads (%)
100
80
60
40
20
0
C02
C05
C10
C15
C17
C18
C22
C31
C33
C36
C02
C05
C10
C15
C17
C18
C22
C31
C33
C36
B
Floral nectary
*E. milii*
*M. indica*
*T. cistoides*
Bacterial
Chloroplast
Mitochondrial
Non-bacterial / unassigned

### Supplemental Figure 2

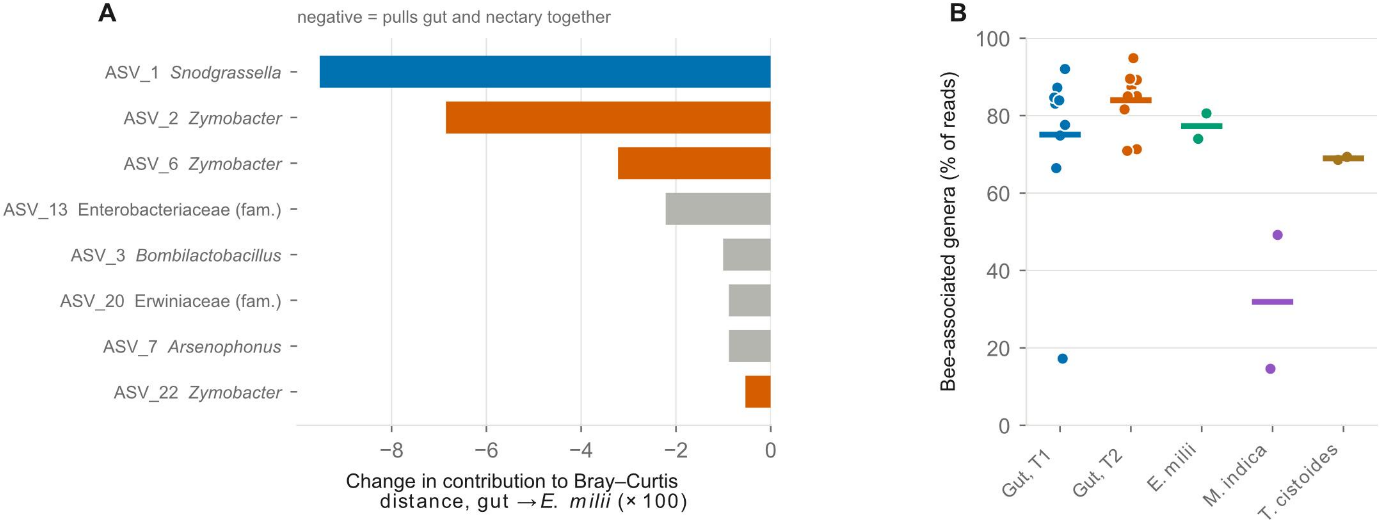

A
negative = pulls gut and nectary together
ASV_1 *Snodgrassella*
ASV_2 *Zymobacter*
ASV_6 *Zymobacter*
ASV_13 Enterobacteriaceae (fam.)
ASV_3 *Bombilactobacillus*
ASV_20 Erwiniaceae (fam.)
ASV_7 *Arsenophonus*
ASV_22 *Zymobacter*
−8 −6 −4 −2 0
Change in contribution to Bray–Curtis distance, gut → *E. milii* (× 100)
B
Bee-associated genera (% of reads)
100
80
60
40
20
0
Gut, T1
Gut, T2
E. milii
M. indica
T. cistoides

### Supplemental Figure 3

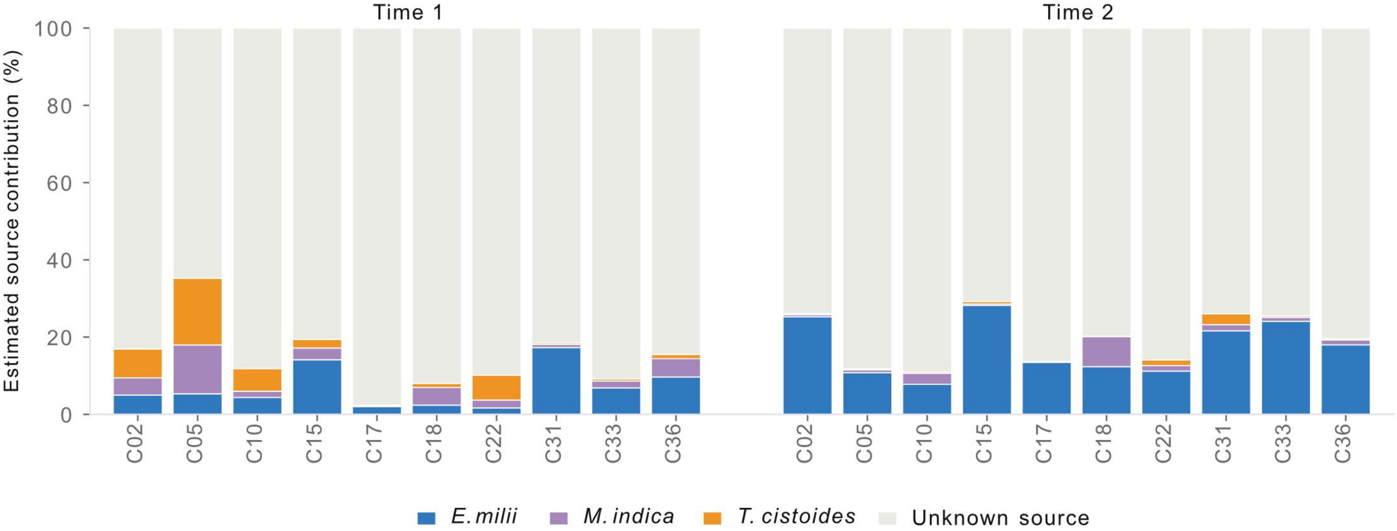

Time 1
Time 2
Estimated source contribution (%)
100
80
60
40
20
0
C02
C05
C10
C15
C17
C18
C22
C31
C33
C36
C02
C05
C10
C15
C17
C18
C22
C31
C33
C36
*E. milii*
*M. indica*
*T. cistoides*
Unknown source

### Supplemental Figure 4

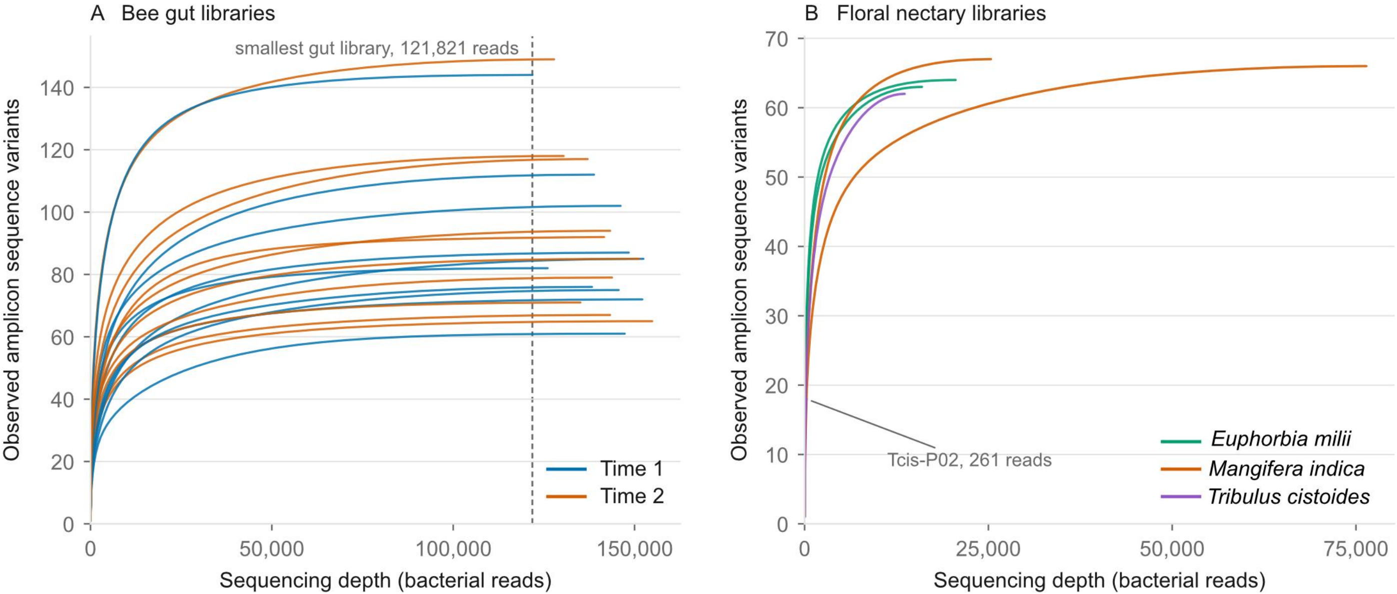

A Bee gut libraries
smallest gut library, 121,821 reads
Observed amplicon sequence variants
0
20
40
60
80
100
120
140
0
50,000
100,000
150,000
Sequencing depth (bacterial reads)
Time 1
Time 2
B Floral nectary libraries
Observed amplicon sequence variants
0
10
20
30
40
50
60
70
0
25,000
50,000
75,000
Sequencing depth (bacterial reads)
Tcis-P02, 261 reads
*Euphorbia milii*
*Mangifera indica*
*Tribulus cistoides*
