## Supplemental Text 1 for "Short-term dynamics of the gut bacterial community of the stingless bee *Tetragonisca angustula*: dominance shifts among resident taxa"


### Supplementary methods

#### Genera counted as bee-associated

The list was fixed before the analysis and comprises the corbiculate bee gut symbionts described in the literature, the nectar- and honey-associated *Acetobacter*aceae, and *Zymobacter*: *Snodgrassella*, *Gilliamella*, *Lactobacillus*, *Bombilactobacillus*, *Apilactobacillus*, *Limosilactobacillus*, *Bifidobacterium*, *Apibacter*, *Frischella*, *Bartonella*, *Schmidhempelia*, *Commensalibacter*, *Bombella*, *Parasaccharibacter*, *Zymobacter*, *Acetobacter*, *Saccharibacter* and *Gluconobacter*. *Zymobacter* is not a described bee gut symbiont in the literature; it is included on the evidence presented in this manuscript. Excluding it lowers the bee-associated fraction of the *E. milii* nectaries from 77.3% to 47.4%, of *T. cistoides* from 69.0% to 58.4%, and of Time 2 guts from 84.0% to 55.0%. ASV_15 is added to the set by ASV identifier: SILVA leaves it unassigned at genus level, but it matches *Gilliamella* sp. AnaM5 at 98.4% identity. Analyses are reported both with and without ASV_15, because the submitted version of the convergence sensitivity analysis did not count it. The list defines the bee-associated fraction of the nectary libraries and is used to ask whether the gut-to-nectary convergence and the source-tracking estimates survive removal of bee-derived taxa.

#### Permutation scheme for the paired PERMANOVA

With ten colonies sampled twice, the exchangeable set under the paired design contains only $2^{10} = 1024$ permutations. This is below minperm, the threshold at which the permute package switches from random sampling to complete enumeration, and that enumeration path could not be used with adonis2 for this design. Restricted permutation was therefore supplied as an explicit matrix: for each of 999 permutations, the two samples of each colony were swapped independently with probability 0.5. The reported $p = 0.004$ is a Monte Carlo estimate drawn from 999 of the 1024 exchangeable permutations; the smallest value attainable under exact enumeration would be $1/1024 = 0.001$.

#### Why time point and colony were fitted as separate models

A two-term model ~ colony + time point on 20 samples from 10 colonies leaves one residual degree of freedom, so its $R^2$ is not interpretable and its F statistic is unstable. Each term was therefore fitted as its own one-term model. The one-term colony model returns $R^2 = 0.488$, which is large in appearance only: the colony term consumes nine of the nineteen available degrees of freedom, and per degree of freedom it explains no more than the residual ($F = 1.06$). Sequential models in both term orders are reported below and give the same qualitative answer.

#### Tests not performed, and why

Multivariate dispersion was not tested by colony or by plant species. With two samples per group the within-group variance is exactly zero, and betadisper returns a degenerate F statistic that is an artifact of division by a near-zero denominator rather than a measure of dispersion.

Good's coverage and Chao1 are not reported as evidence of complete sampling. Both are computed from the number of ASVs seen exactly once in a sample, and DADA2 does not infer such singletons: the mean number per library is 0.04, nineteen of the twenty gut libraries contain none, and the twentieth contains one. Good's coverage therefore runs from 0.999993 to 1.000000, and bias-corrected Chao1 returns the observed richness exactly in every library, so neither quantity carries information about sampling completeness here.

Co-occurrence networks were not constructed. Correlation-based network inference requires more samples than taxa, and this study has ten samples per time point against 229 bacterial genera.

Differential abundance was not tested for the 585 ASVs below the prevalence filter. These are characterized in the main text rather than tested, and no claim is made about consensus or its absence among them.

### Supplementary results

#### Sequential PERMANOVA models (Bray-Curtis, bee gut)

**Table A. Sequential PERMANOVA models of bee gut composition under Bray-Curtis dissimilarity.** Fitted in both term orders with 9,999 free permutations and sequential sums of squares. $F = 5.81$ for the time-point term and 1.57 for colony in both orders.

| Model | Term | p |
| --- | --- | --- |
| ~ Colony + TimePoint | Colony | 0.1017 |
| ~ Colony + TimePoint | TimePoint | 0.0009 |
| ~ TimePoint + Colony | TimePoint | 0.0010 |
| ~ TimePoint + Colony | Colony | 0.1003 |

Single-term models: ~ TimePoint $F = 4.52$, $R^2 = 0.201$, $p = 0.0038$ under free permutation and $p = 0.004$ under permutation restricted within colony; ~ Colony $F = 1.06$, $R^2 = 0.488$, $p = 0.378$. Dispersion by time point $p = 0.916$.

#### UniFrac PERMANOVA

**Table B. PERMANOVA of bee gut composition under weighted and unweighted UniFrac.** Each distance was tested for time point and for colony. The time-point term is reported under unrestricted permutation and under permutation restricted within colony.

| Metric | Term | F | $R^2$ | p |
| --- | --- | --- | --- | --- |
| Weighted | TimePoint | 2.75 | 0.132 | 0.047 unrestricted; 0.007 paired |
| Weighted | Colony | 1.35 | 0.548 | 0.153 |
| Unweighted | TimePoint | 0.68 | 0.036 | 0.993 paired; 0.983 unrestricted |
| Unweighted | Colony | 1.22 | 0.524 | 0.0494 |

A 253-nt alignment carries few phylogenetically informative sites, so the deep branching order of this tree is weakly supported. Unweighted UniFrac counts every branch equally regardless of abundance and therefore depends on that branching order more than weighted UniFrac or Bray-Curtis, both of which are dominated by abundant tips.

### Differential abundance, Time 2 versus Time 1

**Table C. Differential abundance of the eight amplicon sequence variants discussed in the main text, Time 2 against Time 1.** Thirty-nine ASVs present in at least 16 of the 20 gut libraries were tested under four frameworks. Effect sizes from ANCOM-BC2 are converted from natural log to $\log_2$ for comparability with DESeq2. ALDEx2 values are the expected Benjamini-Hochberg corrected p-values under the "all" denominator; the "iqlr" denominator returns the same ordering, with every value between 0.220 and 0.941. The 31 further ASVs meeting the prevalence filter returned no result below any framework’s significance threshold.

| ASV | Genus | T1 % | T2 % | DESeq2 $\log_2$FC | DESeq2 p adj | Centered log-ratio p adj | ANCOM-BC2 $\log_2$FC | ANCOM-BC2 q | ALDEx2 we.eBH |
| --- | --- | --- | --- | --- | --- | --- | --- | --- | --- |
| ASV_2 | *Zymobacter* | 2.091 | 15.797 | +2.299 | $6.9 \times 10^{-5}$ | 0.042 | +2.260 | 0.364 | 0.076 |
| ASV_6 | *Zymobacter* | 1.337 | 11.631 | +2.310 | $7.1 \times 10^{-5}$ | 0.054 | +2.249 | 0.364 | 0.096 |
| ASV_22 | *Zymobacter* | 0.137 | 1.206 | +2.338 | $8.2 \times 10^{-3}$ | 0.142 | +2.008 | 0.364 | 0.202 |
| ASV_30 | Lactobacillaceae (family) | 0.024 | 0.351 | +2.761 | $8.2 \times 10^{-3}$ | 0.142 | +1.022 | 0.890 | 0.249 |
| ASV_7 | *Arsenophonus* | 5.101 | 3.337 | −1.426 | 0.027 | 0.201 | −1.462 | 0.721 | 0.669 |
| ASV_32 | *Vagococcus* | 0.049 | 0.295 | +1.756 | 0.062 | 0.177 | +1.405 | 0.721 | 0.305 |
| ASV_1 | *Snodgrassella* | 55.583 | 36.550 | −1.121 | 0.066 | 0.306 | −1.148 | 0.809 | 0.728 |
| ASV_15 | Orbaceae (family) | 2.933 | 0.890 | −1.696 | 0.066 | 0.201 | −1.868 | 0.721 | 0.669 |

Counts reaching significance: DESeq2 five at p adj $< 0.05$; paired centered log-ratio t-test one at BH $< 0.05$; ANCOM-BC2 none at $q < 0.05$, q being its FDR-adjusted p-value; ALDEx2 none at we.eBH $< 0.05$ under either the all or the iqlr denominator. Among the ASVs reaching significance, no $\log_2$ fold change exceeded 2.8 in absolute value.

### Indicator species analysis (IndVal.g, 999 permutations)

Bee gut by time point: 304 taxa tested, four with nominal $p < 0.05$, none surviving FDR correction (smallest raw $p = 0.018$). Floral nectary by host plant: the same 304 labels were submitted, none reaching nominal $p < 0.05$ (smallest raw $p = 0.185$); 122 of them occur in at least one nectary library.

### The rare-fraction

Of 624 bacterial ASVs, 39 met the prevalence filter for differential abundance and 585 did not; 520 of the latter occur in guts. The rare fraction carried 8.0% of gut reads at Time 1 and 2.8% at Time 2, a difference not supported when colonies were paired ($V = 26$, $p = 0.92$) and driven by library C05.1. Rare richness per library was 54.3 at Time 1 and 55.9 at Time 2 ($V = 18$, $p = 0.39$). Within colonies, ASVs lost between time points had a median of 6 reads at Time 1 against 74 for ASVs retained (Mann-Whitney $p = 2.9 \times 10^{-76}$); 43.7% of lost ASVs were below 5 reads against 3.5% of retained ones. Gained ASVs had a median of 8.5 reads at Time 2, with 39.5% below 5.

### Index misassignment tests

Libraries were indexed combinatorially: four i5 sequences (ACTGAT ×12, CAACTA ×12, CATTTT ×1, GGTAGC ×1) and twelve i7 sequences, each reused two or three times, generating 26 unique pairs. A gut library can misassign into a nectary library only if the two share an index. Emil-P01, Emil-P02, Mind-P01, Mind-P02 and Tcis-P01 each have eight such single-hop donor libraries; Tcis-P02, whose i5 is unique in the run, has two. *Snodgrassella* ASV_1 accounts for 27.5%, 30.2%, 34.9%, 8.6%, 47.2% and 46.7% of bacterial reads in those six libraries respectively, so the library least exposed to misassignment carries one of the strongest signals.

Plant organellar reads per gut library, sorted: 0, 0, 7, 9, 13, 14, 194, 884, 1222, 1240, 1382, 1416, 1465, 1478, 1674, 1833, 1895, 2023, 2411, 6865. The six nectary libraries contributed 698,341 organellar reads to the pool; uniform misassignment at 0.1% would place approximately 27 in every gut library, and cannot produce zeros. ASV_1 totals 1,360,882 reads across the run; uniform misassignment at 1% would place approximately 523 in each nectary library against an observed median of 6,040, requiring a rate near 11% to explain the observation.

#### Microbial source tracking

Nectaries as sources for gut communities, full community: 17.22% of gut composition traced overall, with 82.78% unassigned. By source, *E. milii* 12.08%, *M. indica* 2.69%, *T. cistoides* 2.45%. The *E. milii* contribution rose from 6.88% at Time 1 to 17.28% at Time 2 (paired Wilcoxon $p = 0.0020$). Time 1 gut communities as sources for nectaries: 51.27% of nectary composition traced, 48.73% unassigned, across five nectary sinks. Tcis-P02 was excluded from that direction by the rarefaction depth requirement. Results with bee-associated genera removed are given in S8 Table.

An earlier analysis of the same data returned 51.8% for the nectary-to-gut direction. That value was an artifact of the rarefaction depth: FEAST rarefies every library to a common coverage that defaults to the smallest library, which was Tcis-P02 at 261 bacterial reads. At that depth only dominant taxa remain and the two habitats appear far more alike than they are. Setting coverage explicitly to the minimum within each analysis gives the values reported here.
